# Verifiable versioning of biological sequences enables exact incremental reanalysis

**DOI:** 10.64898/2026.11.30.770141

**Authors:** Mikhail Fedorov

## Abstract

Reference genomes are corrected and replaced, and every alignment and variant call made against an old version must then be recomputed or approximated. We present gl1-seq, which identifies each sequence version by its content and records each update as a certificate that anyone can check against the two versions’ identifiers without holding the sequences. From a certificate and declared properties of a pinned aligner and caller (minimap2 2.28, and a BCFtools 1.21 build modified to call each 5-kb tile independently), gl1-seq reuses the results of the read pairs and calling tiles that satisfy its reuse rules, recomputes the others and merges the two; when those properties hold and the reads are unchanged, the result equals full recomputation record for record. Updating a 30× genome to the Genome in a Bottle masked GRCh38, it re-mapped 1.32% of read pairs, a superset of the 0.072% whose records changed, and took a median of 15.7 min against 1.96 h for full recomputation (7.51×). Its 39 runs, 35 of them on NA12878 (replicates, subsamples and alternative rules included), covered five donors, two assemblies, successive corrections and CRAM archives kept with gl1-seq’s side files, and returned 17.2 billion alignment records and 148 million variant calls identical to full recomputation’s; all 467 runs on synthetic updates built to break reuse, and all 44 targeted cases required to match, were exact as well. None of ten configurations of four published lift-over tools and a region re-mapping procedure built for this study reproduced full recomputation’s output. Lift-over tools and re-mapping of the changed regions alone kept 13.6% recall at the true copies of falsely duplicated medically relevant genes in HG002, against 97.5% for full recomputation and gl1-seq. Read-lifting tools and region re-mapping widened to those copies matched that recall; an adapted AirLift did so with a different set of variants. A planner sends updates that touch most of the genome to full recomputation before any read is mapped.

## Introduction

Reference genomes change. GRCh38 receives patches, the Genome in a Bottle (GIAB) consortium distributes a GRCh38 analysis set in which falsely duplicated regions are masked [1, 2], and the telomere-to-telomere assembly T2T-CHM13 offers a complete alternative [3, 4]. Each change raises the same question for every result computed against the old version [5]: does it still hold? For a 30× human genome the answer has a price. On the machine used here, re-mapping and re-calling one genome took 1.96 h and 55.5 CPU-hours (medians of three runs), and a biobank holds hundreds of thousands of genomes.

Today a laboratory has two kinds of answer. Full recomputation is exact but pays the whole price again. The shortcuts are cheaper but approximate. Lift-over tools move old calls to new coordinates (UCSC liftOver, CrossMap, BCFtools/liftover) [6–8] and cannot see what the reads would now support. Read-lifting tools move old alignments and re-map a subset (LevioSAM2, AirLift with FastRemap, CrossMap on BAM files) [9–11]. Region re-mapping re-aligns the reads of changed regions, as FixItFelix does for GRCh38’s known errors [12]. None of them guarantees that its output equals what full recomputation would give, and none states which results it may have changed.

Two things are missing. The first is a statement of exactly how one reference version differs from another, which a recipient can check without trusting its author. The second is a rule that decides, from that statement and from what each analysis step reads, which results cannot have changed. Version control solved the first problem for source code with content-addressed objects and recorded changes; build systems solve a version of the second for programs whose inputs they track [13, 14]. Genomics has pieces of both. GA4GH refget names a sequence by a digest of its content [15], but a digest does not say how two versions differ, and a chain file states a mapping without proving it. GeStore added incremental updates to unmodified genomics pipelines, running their tools on the new or changed entries of a database and merging the output with stored results [16], and FixItFelix showed that re-mapping the reads of corrected regions recovers variants lost to reference errors [12]. Neither shows that its merged result equals a full rerun. Concurrent work on annotation-database releases reruns an unmodified search program only on the entries whose results a release can change, tests that replay by adding back skipped entries and refuses when any output line changes [17]; like gl1-seq’s, its exactness is conditional on the tool’s behaviour, but it concerns database entries and search programs, not reference sequences, aligners and callers.

gl1-seq supplies both. It stores each sequence as an anchored Merkle sequence tree, a content-defined Merkle tree [18–20] whose root is an identifier that means the same sequence in every implementation, including an Ethereum-compatible contract. An update is a splice certificate: a proof, checked against the two identifiers without the sequences, that the new sequence is a stated edit of the old one. Certified reuse then turns the certificate into decisions. For the aligner (minimap2 [21]) and the caller (BCFtools [22]), declared properties of the programs say which read pairs and which calling tiles can see a change; gl1-seq recomputes those and copies the rest, so that the merged alignments and calls equal full recomputation’s when the properties hold and the reads are those of the original analysis. The certificate proves the edit; the properties are derived from the programs’ source and tested, not proven; and the evidence that they suffice is the equality of whole outputs on the runs measured here. Sampled audits re-map a share of the reused pairs in every run, and a planner predicts before mapping whether reuse will pay. The contribution is this combination: an edit that a recipient verifies from two identifiers, explicit rules for keeping each read pair’s alignments and each calling tile’s calls, and whole-genome evidence that the merged output equals full recomputation down to its ordered records.

We measured gl1-seq in one benchmark campaign on one machine, against full recomputation and five competing tools in ten configurations, on four updates: GIAB’s masked GRCh38 (a documented release), a constructed rearrangement that moves coordinates, and two dense updates that substitute major alleles across the genome. On the documented update gl1-seq was 7.5 times faster than full recomputation (median of three runs) and exact in every run; every competing method differed from full recomputation, and those that moved old calls or alignments without re-mapping them, or re-mapped only the changed regions, lost most of the update’s benefit. On the dense updates the planner chose full recomputation. gl1-seq was equally exact on four further genomes and a second assembly, through successive corrections, from CRAM archives kept with gl1-seq’s side files, at coverages from 2× to 30×, at 6 to 32 threads, and on synthetic updates built to break reuse.

## Results

### Versions as certified edits, and what an update lets an analysis reuse

gl1-seq names every sequence by its content. A sequence is stored as an anchored Merkle sequence tree (AMST), a Merkle tree whose leaf boundaries are chosen from the sequence itself, with every leaf at least as long as the k-mer that places its boundary. Under that condition each leaf and node proves its own canonical form from its own bytes, so the root hash is an identifier that equal sequences share and different sequences do not (under the collision resistance of Keccak-256). Python, Go, C++, JavaScript and an EVM contract compute the same identifier (Supplementary Note 1).

An update is a splice certificate. It states the new sequence as a list of pieces, each a copied range of an old sequence or literal new bases, and it carries only the tree nodes at the seams between pieces. Given a canonical old tree, a recipient who holds the certificate and the two identifiers, but neither sequence, verifies that the new sequence is exactly that edit of the old one (Theorem 6). For a local change the certificate is small: GIAB’s second masked GRCh38 release is 7 certificates of 445,937 bytes in all, built in 55.5 s and verified in 0.1 s. A certificate’s size follows its seams rather than the genome, with bounded exceptions: an indel in a stretch without anchors re-cuts leaves to the stretch’s end, and in long runs of identical leaves verification takes many more steps than the certificate holds objects (Supplementary Note 1, Propositions 8 and 8.1). A verified certificate is also a proven coordinate map, in which every lifted interval is shown to hold the same bases.

Certified reuse turns a certificate into decisions about results. For one analysis step P, reference R and new reference R*^′^*, a reuse contract states conditions under which P(R*^′^*, x) equals P(R, x) moved through the certificate. Each condition is certified by the certificate, reported by the program itself, declared from the program’s source and tested in every run, or audited by recomputation. A condition a run cannot settle sends that input to recomputation. If every step’s contract holds, the merged output of a pipeline equals full reprocessing (Supplementary Notes 2 and 3).

For the aligner, minimap2 2.28 with the short-read preset, the original analysis is mapped once by a build that adds a per-pair report: where the chains that went on to alignment lay, and where the aligner met equal candidates. With the report’s tags removed its output equals stock minimap2’s, which the benchmark checks on the full read set (761,718,504 records). After an update gl1-seq reads every pair once and computes the minimizers minimap2 could use. For an update that keeps coordinates, a pair is re-mapped only if one of them lies in a zone of the index that the update changes and could join a chain near a change; otherwise its old records are kept and moved through the certificate. When the update moves sequence, a pair that this test would keep but that has a minimizer in a moved piece is kept only if a moving rule, stationary or tie-free, allows it (Methods). Re-mapped pairs are aligned with stock minimap2, and the merge writes the new BAM file in samtools sort’s order, by coordinate and strand with ties in the pairs’ original order, copying every compressed block whose records did not change.

For the caller, BCFtools 1.21 mpileup and call, every analysis of real reads calls 5-kb content-defined tiles. A tile’s calls are kept, with positions moved, unless a record the caller reads changed within the tile’s pad, or the reference sequence the caller can scan beyond an indel (its reach) was not copied in one piece. The remaining tiles are called again, many per process, with a build that starts each tile from a fresh caller state, so that each tile gets the records it gets alone. Before any decision gl1-seq checks the reads against a record made by the original analysis: for FASTQ files, each file’s size, the number of pairs and a SHA-256 over the CRC-32 checksums and lengths that its compressed blocks store, a fingerprint that catches a wrong or damaged file but is not a cryptographic commitment to the reads; for reads given back from an archived alignment, a digest of the read pairs themselves. Exactness therefore also assumes that the reads are those the original analysis mapped. In every run a keyed sample of reused pairs is re-mapped as an audit, and a planner estimates before mapping whether reuse will be faster than full recomputation (Figure 1).

### The benchmark: four updates, twelve arms, one machine

All benchmark measurements come from one campaign (v62) on one machine: an AMD Ryzen 9 8945HX with 32 hardware threads, 64 GB of DDR5 memory in two channels (61 GB visible to the system) and a 2-TB NVMe disk. The main sample is NA12878 (HG001) at a nominal 30×: 379,067,602 read pairs of 2 × 150 bases (113.7 Gb) from the 1000 Genomes high-coverage collection [23]. Every arm starts from the same original analysis of these reads against GRCh38. The arms that produce alignments end with an indexed BAM file and calls on the new reference; the lift-over arms that act on calls end with a VCF file.

Four updates span what a laboratory meets (Table 1, Supplementary Table 4):

- **grc-v2**, a documented update and the headline: GIAB’s GRCh38 analysis set with the GRC exclusions masked, second release [2]. It sets 1,237,765 bases in 12 intervals of 7 sequences to N: falsely duplicated copies and contamination. The difference between the two published FASTA files matched the publisher’s interval list base for base.
- **rearrange**, a constructed update that moves coordinates: on chr1, a 200-kb block moved 30 Mb downstream, a 20-kb deletion and a 5-kb insertion of new sequence.
- **major-snv** and **major**, constructed dense updates in the manner of a major-allele reference [24]: every site of the 1000 Genomes 30× panel [23] with an alternative allele frequency above 0.5, as substitutions only (coordinates kept) or with indels (coordinates move), in 23 sequences.

**Figure 1.**
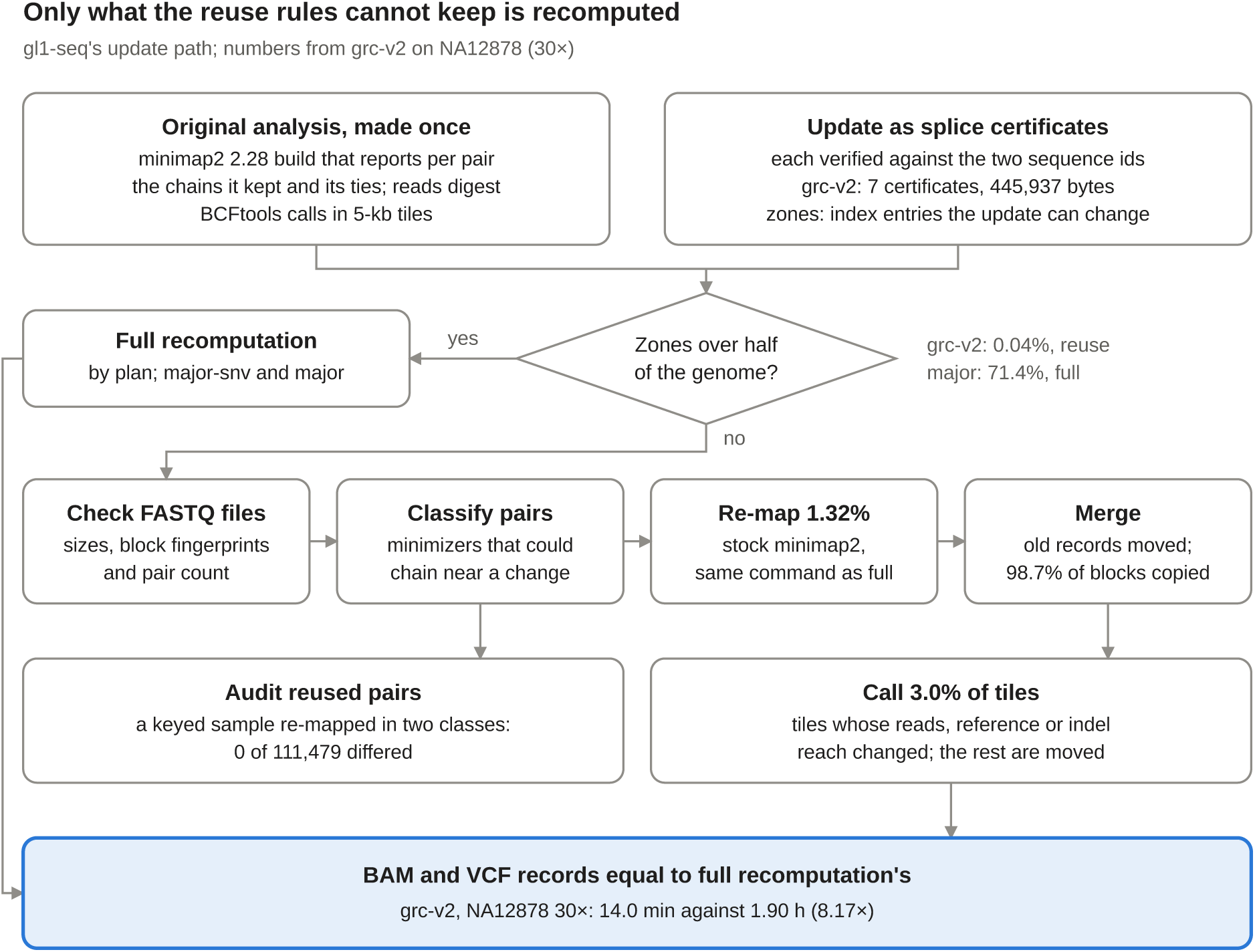
An update from certificate to outputs equal to full recomputation. The original analysis maps the reads once with the reporting build of minimap2, keeps per-pair reports and calls 5-kb tiles. An update arrives as verified splice certificates. gl1-seq checks the FASTQ files’ sizes, block fingerprints and pair count against the original analysis’ record, classifies every pair, re-maps the pairs whose minimizers could join a chain near a change, merges them with the moved old records, and calls again the tiles whose reads or reference reach changed. Audits re-map a keyed sample of reused pairs and call a keyed 1% of the kept tiles again: on grc-v2 for NA12878, gl1-seq called 17,718 of 583,023 tiles (3.0%), and its audit called 5,679 kept tiles again, none of which differed. A planner sends dense updates to full recomputation.

Twelve arms ran on each update where they apply: full recomputation, gl1-seq and ten configurations of five competing tools. Full recomputation pipes minimap2 into samtools sort, writes the index while sorting and calls all tiles, 32 at a time. This declared pipeline is the target of exactness throughout: minimap2 2.28 with the short-read preset and samtools sort, then BCFtools 1.21 mpileup and call over 5-kb content-defined tiles, with a build that resets the caller’s state before each tile (Methods). An exact update reproduces this pipeline’s output, not the output of other pipelines. gl1-seq ran with its default alignment rule; on grc-v2 it also ran under three other rules and without the reach check, and on the moving updates under both moving rules. The competing tools were LevioSAM2 0.5.0 [9], AirLift [10] with FastRemap 1.0.0 [11], adapted to this pipeline (Methods), CrossMap 0.7.3 [7] on BAM and on VCF files, BCFtools/liftover 1.21 [8], and region re-mapping in the manner of FixItFelix [12]. The lift-over tools ran on the calls as written and on normalised calls; region re-mapping ran on the changed regions alone, on those regions and the partner loci of the masked copies, and on both with gl1-seq’s call planner. AirLift ran on grc-v2 and rearrange only. Speeds and rankings hold for these configurations on this pipeline and machine; LevioSAM2 and AirLift were built and evaluated by their authors for lifts between other references and with other downstream pipelines [9, 10].

The arms followed one resource rule: every program was given all 32 threads (E4 alone varies the count), and programs running together, such as minimap2 and samtools sort in a pipe, shared them; the arms used the same sort memory, the same tool builds and the default compression level. Before each timed arm the campaign trimmed the disk, required a test write of at least 300 MB/s and waited for the CPU to cool below 60 °C. A keyed 1% subsample of the reads ran every arm before the campaign as a pilot; it found no problem. Each output was compared with full recomputation’s: BAM records in order and call records field by field, with the index checked against samtools’ index of the same file, and accuracy against GIAB’s v4.2.1 benchmark [25] for updates that keep coordinates.

**Figure 2.**
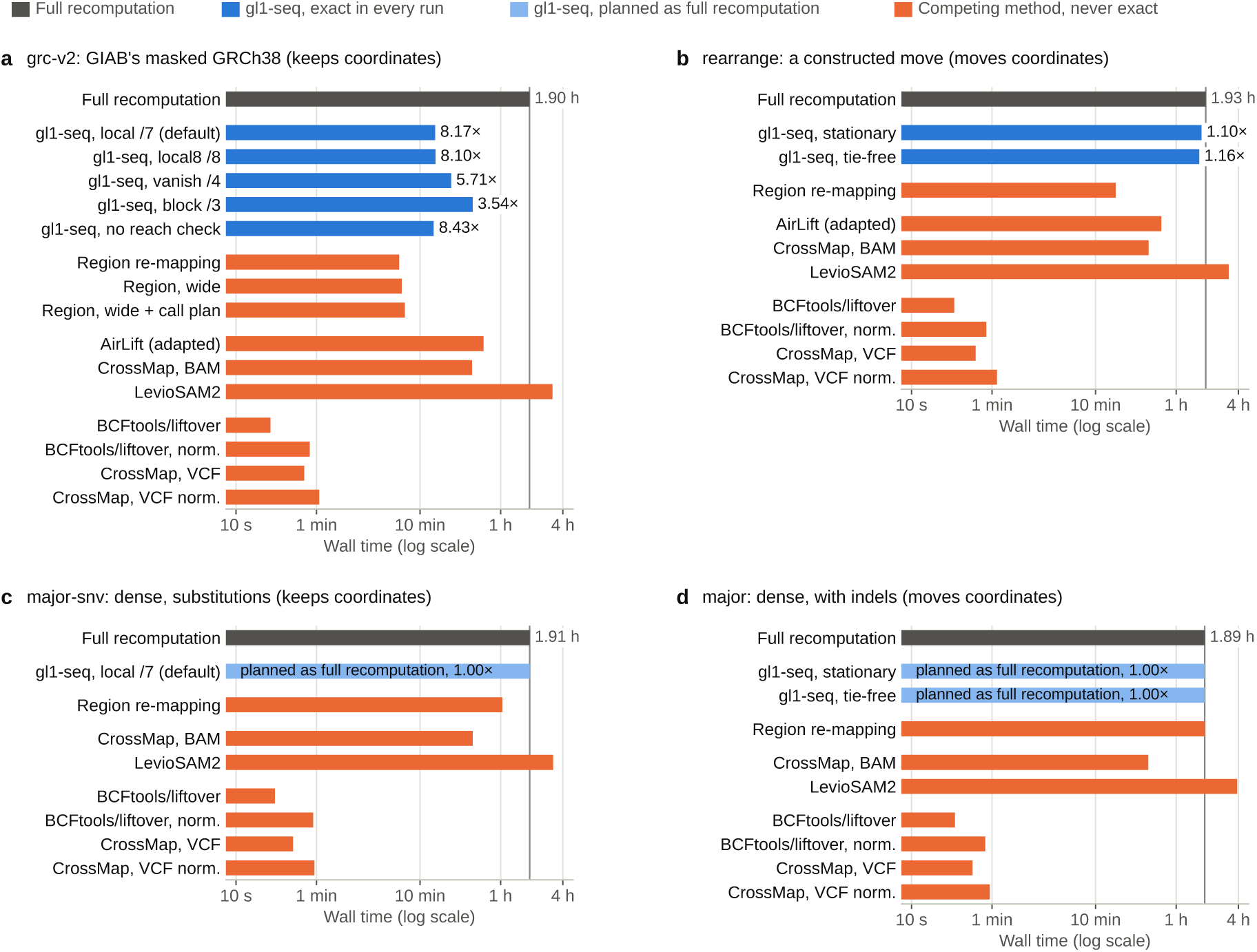
Wall time of every arm on four updates (E1; NA12878 30×, one run each). **a**, grc-v2. **b**, rearrange. **c**, major-snv. **d**, major. Log scale; the vertical line marks full recomputation’s wall time. gl1-seq (blue) ran under each of its alignment or moving rules and was exact in every run; its speedup over full recomputation is printed beside its bars. On major-snv and major the planner chose full recomputation before mapping (light blue). Competing methods (orange) were never exact; AirLift (adapted; Methods) ran on grc-v2 and rearrange, and the wide region re-mapping arms on grc-v2 only.

Eleven further experiments each test one question (Methods): three runs of the replicated arms (E2), four further genomes (E3), thread counts (E4), coverage (E5), two successive corrections (E6), synthetic updates built to break reuse (E7), the audits pooled over every stage (E8), the planner (E9), CRAM archives (E10), a second assembly (E11) and two successive moving updates (E12).

### An exact update of a 30× genome after GIAB’s masking of false duplications

gl1-seq updated NA12878’s analysis to the masked GRCh38 in 14.0 min, against 1.90 h for full recomputation: 8.17 times faster, with 6.05 against 55.42 CPU-hours (Table 1, Figure 2). Its alignment records equalled full recomputation’s one by one and in order, its index equalled samtools’ index of the same file, and its calls equalled full recomputation’s record for record. Against a full arm calling 250-kb tiles instead of 5-kb ones, which saves full recomputation 48.9 s, the speedup is 8.11×.

gl1-seq re-mapped 5,007,137 of 379,067,602 pairs (1.32%) and called 17,718 of 583,023 tiles (3.0%; Table 2). The merge copied 98.7% of the old BAM file’s compressed blocks unchanged. Of the re-mapped pairs, 273,002 came out with a record that differed in any byte, and 224,484 with a record that differed as the caller reads it (Supplementary Table 8). Hence an exact rule could have re-mapped as few as 0.07% of the pairs; the default rule re-maps about 18 times that.

**Table 1.** Speed, exactness and accuracy of every arm (E1; NA12878 30×, 379,067,602 pairs; one run each). Speedup against full recomputation’s wall time; in parentheses, against a full arm calling 250-kb tiles (48.9 s less). Exact: BAM records in order and VCF records equal full recomputation’s, and the index equals samtools’ index of the same file. Otherwise the share of reads placed differently and of full recomputation’s call records reproduced identically. F1 by rtg vcfeval against full recomputation’s calls (on its own row, full recomputation’s calls against themselves: a self-comparison reference value, below 1 because some records overlap) and against GIAB v4.2.1 (updates that keep coordinates). AirLift (adapted): its published pipeline with the changes given in Methods. Skipped by design: AirLift on major-snv and major; wide region re-mapping on rearrange, major-snv and major. F1 scores are rtg vcfeval’s, to the four decimals it prints, and count all records; with the intervals of records the scorer cannot assess left out (Methods), full recomputation’s calls score 0.9907 against GIAB on grc-v2. The lift-over arms that act on calls produce a VCF file only, so their speedups compare a smaller task with full recomputation’s alignments and calls. Times are per genome and leave out the preparation shared by every genome on an update (Supplementary Table 4): on major-snv and major, which the planner sent to full recomputation, building and verifying the certificates, exporting the plans and preparing the zones took 65 and 69 min. Medians over three runs, with 95% intervals, are in Supplementary Table 1.

| **Update** | **Arm** | **Wall** | **CPU** | **Peak memory** | **Speedup** | **Exact / reads placed differently** | **Call records identical** | **F1 vs full** | **F1 vs GIAB** |
|---|---|---|---|---|---|---|---|---|---|
| grc-v2 | Full recomputation | 1.90 h | 55.42 h | 30.6 GB | 1.00× | baseline | – | 0.9948 | 0.9902 |
| grc-v2 | gl1-seq (local, /7) | 14.0 min | 6.05 h | 24.2 GB | 8.17× (8.11×) | exact | 100% | 0.9948 | 0.9902 |
| grc-v2 | gl1-seq (block, /3) | 32.2 min | 14.87 h | 38.2 GB | 3.54× (3.51×) | exact | 100% | 0.9948 | 0.9902 |
| grc-v2 | gl1-seq (vanish, /4) | 20.0 min | 9.27 h | 26.8 GB | 5.71× (5.67×) | exact | 100% | 0.9948 | 0.9902 |
| grc-v2 | gl1-seq (local8, /8) | 14.1 min | 5.86 h | 22.1 GB | 8.10× (8.05×) | exact | 100% | 0.9948 | 0.9902 |
| grc-v2 | gl1-seq, no reach check | 13.5 min | 6.02 h | 23.7 GB | 8.43× (8.37×) | exact | 100% | 0.9948 | 0.9902 |
| grc-v2 | LevioSAM2 | 3.17 h | 51.94 h | 35.8 GB | 0.60× | 0.001% | 99.57% | 0.9946 | 0.9902 |
| grc-v2 | AirLift (adapted) | 41.0 min | 8.52 h | 21.5 GB | 2.78× | 0.002% | 88.70% | 0.9935 | 0.9902 |
| grc-v2 | CrossMap, BAM | 31.8 min | 10.74 h | 15.4 GB | 3.59× | 0.118% | 88.39% | 0.9933 | 0.9902 |
| grc-v2 | CrossMap, VCF | 45.5 s | 34.0 s | 0.7 GB | 150.27× | – | 82.89% | 0.8337 | 0.8769 |
| grc-v2 | CrossMap, VCF normalised | 1.1 min | 55.3 s | 0.6 GB | 107.67× | – | 82.85% | 0.9487 | 0.9560 |
| grc-v2 | BCFtools/liftover | 21.5 s | 16.0 s | 0.7 GB | 318.20× | – | 83.74% | 0.9946 | 0.9902 |
| grc-v2 | BCFtools/liftover, normalised | 51.4 s | 40.4 s | 0.7 GB | 132.99× | – | 83.68% | 0.9875 | 0.9863 |
| grc-v2 | Region re-mapping | 6.3 min | 33.4 min | 16.6 GB | 18.17× | 0.002% | 99.84% | 0.9946 | 0.9902 |
| grc-v2 | Region re-mapping, wide | 6.6 min | 34.1 min | 16.9 GB | 17.18× | 0.002% | 99.87% | 0.9948 | 0.9902 |
| grc-v2 | Region re-mapping, wide + call plan | 7.1 min | 36.6 min | 16.9 GB | 16.05× | 0.002% | 99.88% | 0.9948 | 0.9902 |
| rearrange | Full recomputation | 1.93 h | 55.60 h | 30.7 GB | 1.00× | baseline | – | 0.9948 | – |
| rearrange | gl1-seq (stationary) | 1.76 h | 50.70 h | 40.3 GB | 1.10× (1.09×) | exact | 100% | 0.9948 | – |
| rearrange | gl1-seq (tie-free) | 1.67 h | 49.27 h | 41.6 GB | 1.16× (1.15×) | exact | 100% | 0.9948 | – |
| rearrange | LevioSAM2 | 3.22 h | 51.95 h | 35.8 GB | 0.60× | 0.041% | 98.94% | 0.9945 | – |
| rearrange | AirLift (adapted) | 43.1 min | 8.36 h | 21.4 GB | 2.69× | 0.320% | 87.92% | 0.9933 | – |
| rearrange | CrossMap, BAM | 32.4 min | 10.63 h | 15.4 GB | 3.57× | 0.405% | 87.63% | 0.9933 | – |
| rearrange | CrossMap, VCF | 41.6 s | 34.7 s | 0.7 GB | 167.18× | – | 82.06% | 0.8337 | – |
| rearrange | CrossMap, VCF normalised | 1.1 min | 55.6 s | 0.6 GB | 104.19× | – | 82.01% | 0.9487 | – |
| rearrange | BCFtools/liftover | 25.9 s | 16.5 s | 0.7 GB | 268.60× | – | 82.89% | 0.9946 | – |
| rearrange | BCFtools/liftover, normalised | 52.7 s | 41.3 s | 0.7 GB | 131.87× | – | 82.84% | 0.9875 | – |
| rearrange | Region re-mapping | 15.6 min | 4.87 h | 36.6 GB | 7.43× | 0.024% | 98.92% | 0.9946 | – |
| major-snv | Full recomputation | 1.91 h | 54.69 h | 29.9 GB | 1.00× | baseline | – | 0.9939 | 0.9844 |
| major-snv | gl1-seq | full recomputation by plan |  |  | 1.00× | exact (full) |  |  |  |
| major-snv | LevioSAM2 | 3.22 h | 51.19 h | 35.8 GB | 0.59× | 0.275% | 84.65% | 0.9892 | 0.9845 |
| major-snv | CrossMap, BAM | 32.2 min | 10.80 h | 15.4 GB | 3.56× | 0.780% | 72.76% | 0.9828 | 0.9842 |
| major-snv | CrossMap, VCF | 35.5 s | 30.5 s | 0.5 GB | 194.01× | – | 49.52% | 0.6554 | 0.7962 |
| major-snv | CrossMap, VCF normalised | 57.2 s | 47.0 s | 0.4 GB | 120.28× | – | 49.49% | 0.8024 | 0.9264 |
| major-snv | BCFtools/liftover | 23.7 s | 17.0 s | 0.7 GB | 289.83× | – | 50.30% | 0.9551 | 0.9836 |
| major-snv | BCFtools/liftover, normalised | 55.6 s | 42.4 s | 0.7 GB | 123.80× | – | 50.28% | 0.9467 | 0.9776 |
| major-snv | Region re-mapping | 1.04 h | 29.00 h | 40.7 GB | 1.84× | 0.236% | 95.59% | 0.9919 | 0.9844 |
| major | Full recomputation | 1.89 h | 54.27 h | 29.9 GB | 1.00× | baseline | – | 0.9948 | – |
| major | gl1-seq (both moving rules) | full recomputation by plan |  |  | 1.00× | exact (full) |  |  |  |
| major | LevioSAM2 | 3.89 h | 63.80 h | 35.8 GB | 0.49× | 0.508% | 82.08% | 0.9896 | – |
| major | CrossMap, BAM | 32.2 min | 10.79 h | 18.8 GB | 3.51× | 3.400% | 64.98% | 0.9080 | – |
| major | CrossMap, VCF | 38.7 s | 32.2 s | 0.5 GB | 175.47× | – | 47.98% | 0.6607 | – |
| major | CrossMap, VCF normalised | 56.9 s | 48.6 s | 0.4 GB | 119.41× | – | 47.96% | 0.7705 | – |
| major | BCFtools/liftover | 26.3 s | 17.6 s | 0.7 GB | 258.97× | – | 48.56% | 0.9388 | – |
| major | BCFtools/liftover, normalised | 51.4 s | 43.0 s | 0.7 GB | 132.24× | – | 48.54% | 0.9283 | – |
| major | Region re-mapping | 1.89 h | 54.01 h | 41.6 GB | 1.00× | 0.114% | 97.13% | 0.9933 | – |

**Table 2.**
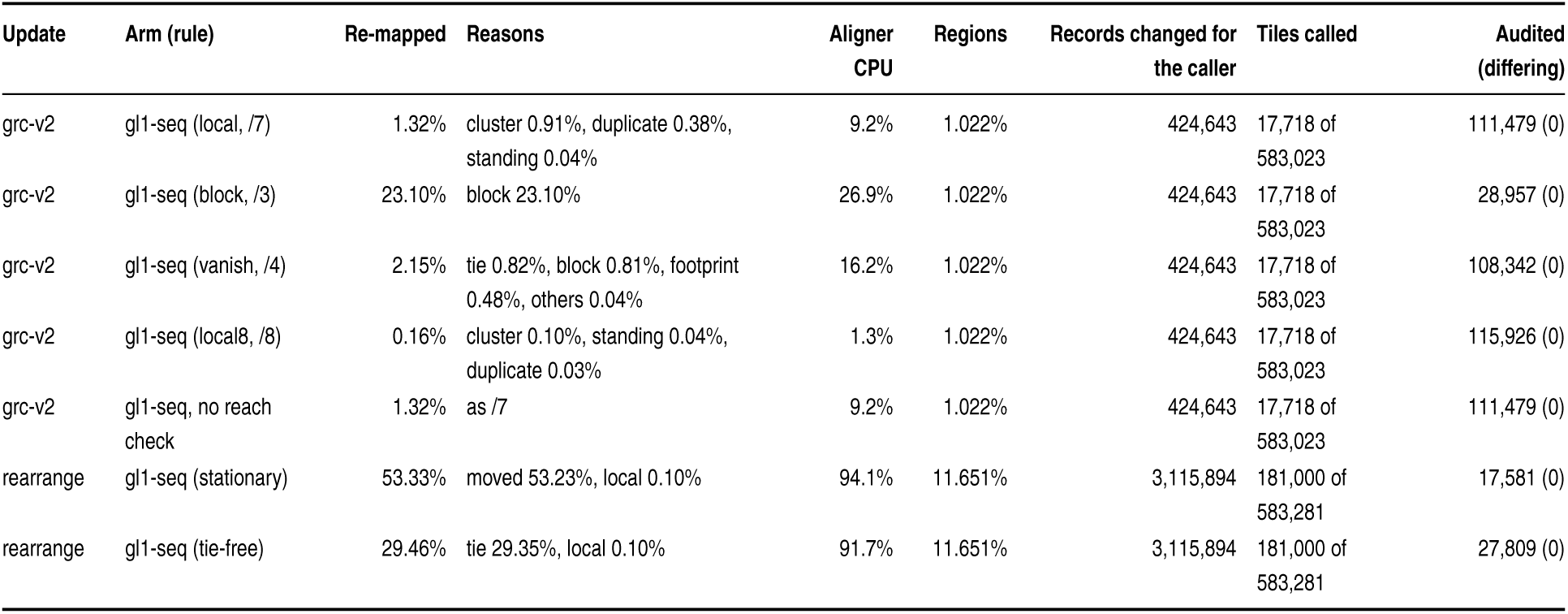
Why gl1-seq re-maps the pairs it re-maps (E1). Share of 379,067,602 pairs re-mapped, by the first reason that applies; aligner CPU re-spent as a share of full recomputation’s; the share of the genome in call regions; alignment records changed as the caller reads them; tiles called; and audited reused pairs (differing). Pairs re-mapped that came out changed are in Supplementary Table 8.

| **Update** | **Arm (rule)** | **Re-mapped** | **Reasons** | **Aligner CPU** | **Regions** | **Records changed for the caller** | **Tiles called** | **Audited (differing)** |
|---|---|---|---|---|---|---|---|---|
| grc-v2 | gl1-seq (local, /7) | 1.32% | cluster 0.91%, duplicate 0.38%, standing 0.04% | 9.2% | 1.022% | 424,643 | 17,718 of 583,023 | 111,479 (0) |
| grc-v2 | gl1-seq (block, /3) | 23.10% | block 23.10% | 26.9% | 1.022% | 424,643 | 17,718 of 583,023 | 28,957 (0) |
| grc-v2 | gl1-seq (vanish, /4) | 2.15% | tie 0.82%, block 0.81%, footprint 0.48%, others 0.04% | 16.2% | 1.022% | 424,643 | 17,718 of 583,023 | 108,342 (0) |
| grc-v2 | gl1-seq (local8, /8) | 0.16% | cluster 0.10%, standing 0.04%, duplicate 0.03% | 1.3% | 1.022% | 424,643 | 17,718 of 583,023 | 115,926 (0) |
| grc-v2 | gl1-seq, no reach check | 1.32% | as /7 | 9.2% | 1.022% | 424,643 | 17,718 of 583,023 | 111,479 (0) |
| rearrange | gl1-seq (stationary) | 53.33% | moved 53.23%, local 0.10% | 94.1% | 11.651% | 3,115,894 | 181,000 of 583,281 | 17,581 (0) |
| rearrange | gl1-seq (tie-free) | 29.46% | tie 29.35%, local 0.10% | 91.7% | 11.651% | 3,115,894 | 181,000 of 583,281 | 27,809 (0) |

**Figure 3.**
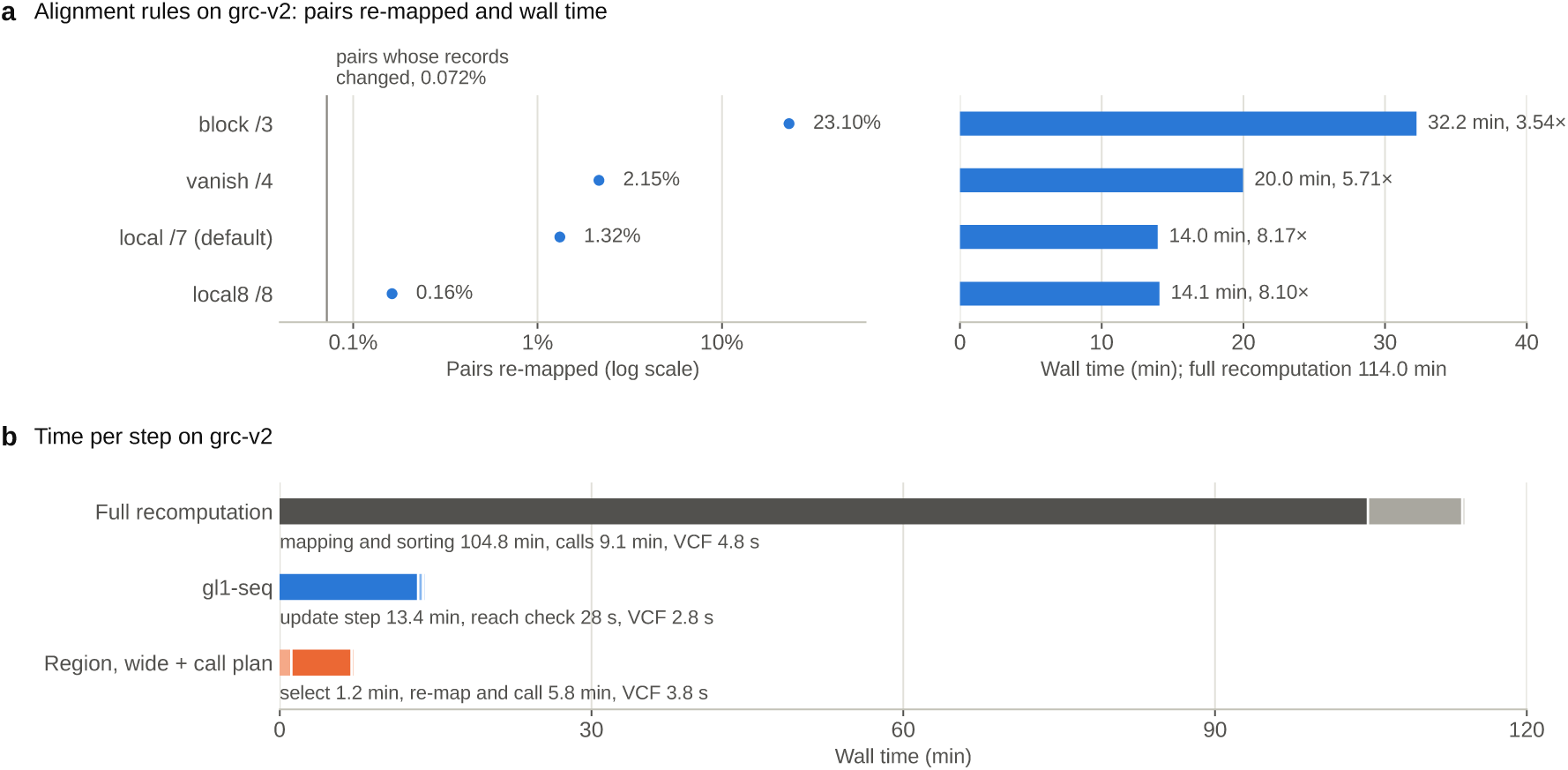
What gl1-seq re-maps and where the time goes (E1, grc-v2). **a**, Pairs re-mapped (log scale) and wall time under each alignment rule. The vertical line marks the 0.072% of pairs whose records changed, the least an exact rule could re-map. **b**, Wall time per step for full recomputation, gl1-seq and wide region re-mapping with gl1-seq’s call planner, which plans from its own alignments: it called 2,815 tiles and audited none, against gl1-seq’s 17,718 called and 5,679 audited. gl1-seq’s update is one streamed step that classifies, re-maps, merges and calls.

The four alignment rules trade re-mapping against the cost of deciding (Figure 3). Re-mapping every pair with a minimizer in a changed zone (rule /3) re-mapped 23.10% of pairs in 32.2 min (3.54×); the vanish rule (/4) 2.15% in 20.0 min (5.71×); the default local rule (/7) 1.32% in 14.0 min; and replaying minimap2’s chaining (/8) 0.16% in 14.1 min (8.10×). Every rule was exact. Because /8 re-mapped eight times fewer pairs than /7 in the same time, re-mapping no longer sets the update’s time: what remains is the pass that reads all 379 million pairs, the merge that writes the 35-GB BAM file, and the calls.

The reach check costs 28 s per update. Without it the arm took 13.5 min (8.43×) and was equally exact here: no tile on this update had to be called for its reach alone. One tile’s indel scan reached beyond its pad (the widest scan reached 398 bases past a tile) but stayed inside an unchanged piece, so its calls were correctly kept.

**Figure 4.**
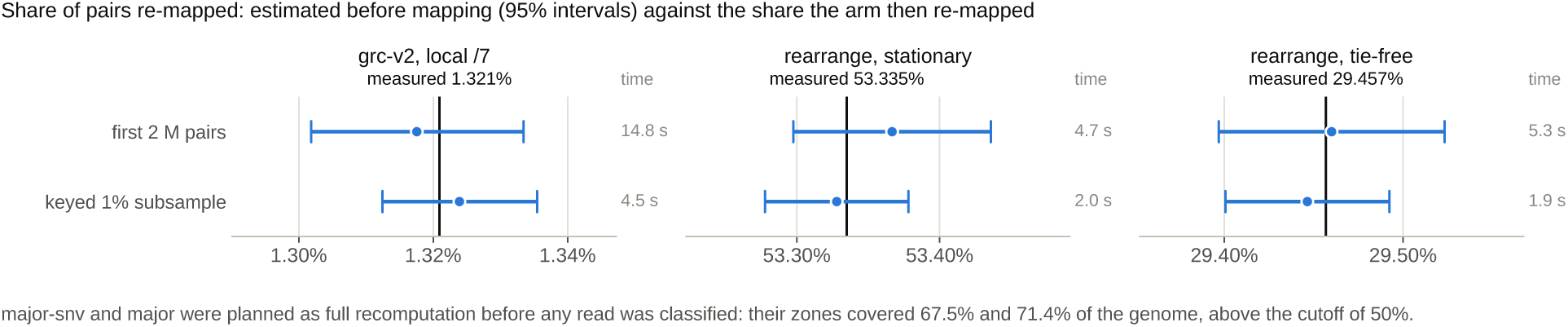
The planner (E9). The share of pairs each update re-maps, estimated before mapping from the first two million pairs and from a keyed 1% subsample (95% intervals; the time each estimate took at right), against the share the E1 arm then re-mapped (vertical line). Every interval covered the measured share. major-snv and major were planned as full recomputation from their zones alone.

The audits re-mapped 111,479 of the pairs gl1-seq reused, sampled by a keyed hash in two classes at rates of 10^−4^ and 10^−3^. None differed from its reused records, which bounds the rate of wrong reuse among this run’s reused pairs at 1.1 × 10^−4^ (one-sided, 95%). The planner’s a priori estimate of the re-mapped share, made before any pair was mapped, was 1.318% (95% interval 1.302–1.333%) from the first two million pairs in 14.8 s, and 1.324% (1.312–1.335%) from a keyed subsample across the input in 4.5 s; the measured share was 1.321%, and the planned speedup 8.03× (Figure 4). Over three runs of each arm (E2), the median speedup was 7.51× (95% bootstrap interval 7.28–8.43, which with three runs per arm describes repeatability on this machine), and every run was exact (Supplementary Table 1).

### Competing methods are fast but not exact

No competing method reproduced full recomputation on grc-v2 (Table 3, Figure 5). Region re-mapping was the strongest. Re-aligning the reads of the changed regions took 6.3 min (18.17×); widening the regions to the partner loci of the masked copies took 6.6 min (17.18×), and planning its calls with gl1-seq’s call planner 7.1 min (16.05×). Each placed 0.002% of reads differently from full recomputation and reproduced 99.84%, 99.87% and 99.88% of its call records. The last arm runs gl1-seq’s planner on its own alignments, which differ from full recomputation’s, so it called 2,815 tiles and audited none, where gl1-seq called 17,718 and audited 5,679. It took half gl1-seq’s time (7.1 against 14.0 min), with 0.12% of call records different; this end-to-end comparison does not divide the difference between the pairs re-mapped, the tiles called and the audits.

The read-lifting tools were slower or less exact. LevioSAM2 took 3.17 h, longer than full recomputation (0.60×); it placed 0.001% of reads differently and reproduced 99.57% of call records. AirLift (adapted) took 41.0 min (2.78×), not counting a one-time 36.6-min BWA index it needs; CrossMap on the BAM file took 31.8 min (3.59×). Both rewrote the mate fields or template lengths of about 98% of reads and the proper-pair flag the caller reads of about 0.5%. They reproduced 88.70% and 88.39% of call records, and CrossMap placed 0.118% of reads elsewhere or left them unmapped.

Lift-over of calls was the fastest and the least informative. BCFtools/liftover took 21.5 s (318×) and reproduced 99.96% of full recomputation’s alleles once both call sets were normalised, but only 83.74% of its records as written. CrossMap on the VCF file took 45.5 s (150×) and reproduced 81.9% of the alleles: version 0.7.3 rebuilds each indel from its first base, which turns some deletions into insertions. On normalised input it rejected 477,783 records and reproduced 90.4%.

Against GIAB’s benchmark, every method that re-maps reads tied full recomputation genome-wide at F1 0.9902 (Figure 5c). The update’s effect lies at the partner loci: the true copies of the masked false duplications, holding 131 benchmark variants in 10 intervals (Supplementary Table 7). There, recall rose from 18.3% (24 variants) on the old reference to 97.7% (128) after full recomputation, and gl1-seq gave the same calls. LevioSAM2, AirLift and wide region re-mapping also recovered them. The lift-over tools, CrossMap on BAM files and narrow region re-mapping kept the old reference’s 18% (17.6% for CrossMap on VCF files): they carry the old calls over and miss what the update was made for. BCFtools/liftover and narrow region re-mapping scored exactly as the old reference, true and false calls included.

**Table 3.** Inexact arms against full recomputation, in detail (E1). Reads: the first kind of difference that applies to a read’s primary records, as a share of the 379,067,602 read pairs, compared by name. Calls: full recomputation’s VCF records reproduced identically, with the same genotype but other fields differing, with another genotype, or missed; and records only the arm has.

| **Update** | **Arm** | **Mapped in one file only** | **Placed elsewhere** | **FLAG** | **Mate fields or TLEN only** | **MAPQ only** | **Calls identical** | **Same genotype, other fields** | **Other genotype** | **Missed** | **Extra** |
|---|---|---|---|---|---|---|---|---|---|---|---|
| grc-v2 | LevioSAM2 | 0.000% | 0.001% | 0.000% | 0.000% | 0.005% | 99.575% | 0.404% | 0.004% | 0.017% | 733 |
| grc-v2 | AirLift (adapted) | 0.000% | 0.002% | 0.542% | 98.517% | 0.000% | 88.697% | 11.161% | 0.038% | 0.104% | 5,412 |
| grc-v2 | CrossMap, BAM | 0.009% | 0.109% | 0.491% | 97.833% | 0.001% | 88.388% | 11.428% | 0.040% | 0.144% | 5,300 |
| grc-v2 | CrossMap, VCF | – | – | – | – | – | 82.894% | 0.106% | 0.001% | 16.998% | 791,908 |
| grc-v2 | CrossMap, VCF normalised | – | – | – | – | – | 82.847% | 0.106% | 0.001% | 17.046% | 425,816 |
| grc-v2 | BCFtools/liftover | – | – | – | – | – | 83.738% | 0.107% | 0.001% | 16.153% | 791,587 |
| grc-v2 | BCFtools/liftover, normalised | – | – | – | – | – | 83.685% | 0.107% | 0.001% | 16.207% | 862,451 |
| grc-v2 | Region re-mapping | 0.000% | 0.002% | 0.000% | 0.000% | 0.029% | 99.839% | 0.120% | 0.002% | 0.039% | 57 |
| grc-v2 | Region re-mapping, wide | 0.000% | 0.002% | 0.000% | 0.000% | 0.013% | 99.873% | 0.119% | 0.001% | 0.007% | 54 |
| grc-v2 | Region re-mapping, wide + call plan | 0.000% | 0.002% | 0.000% | 0.000% | 0.013% | 99.876% | 0.122% | 0.000% | 0.002% | 33 |
| rearrange | LevioSAM2 | 0.000% | 0.041% | 0.000% | 0.000% | 0.068% | 98.942% | 1.026% | 0.006% | 0.026% | 1,413 |
| rearrange | AirLift (adapted) | 0.000% | 0.320% | 0.538% | 98.230% | 0.000% | 87.924% | 11.913% | 0.041% | 0.121% | 6,266 |
| rearrange | CrossMap, BAM | 0.000% | 0.405% | 0.486% | 97.554% | 0.001% | 87.628% | 12.206% | 0.042% | 0.124% | 6,373 |
| rearrange | CrossMap, VCF | – | – | – | – | – | 82.057% | 0.953% | 0.004% | 16.986% | 792,773 |
| rearrange | CrossMap, VCF normalised | – | – | – | – | – | 82.010% | 0.953% | 0.004% | 17.033% | 426,668 |
| rearrange | BCFtools/liftover | – | – | – | – | – | 82.894% | 0.961% | 0.004% | 16.141% | 792,465 |
| rearrange | BCFtools/liftover, normalised | – | – | – | – | – | 82.841% | 0.960% | 0.004% | 16.195% | 863,180 |
| rearrange | Region re-mapping | 0.000% | 0.024% | 0.000% | 0.000% | 0.023% | 98.925% | 1.048% | 0.004% | 0.023% | 1,127 |
| major-snv | LevioSAM2 | 0.007% | 0.267% | 0.000% | 0.000% | 0.833% | 84.654% | 14.912% | 0.120% | 0.314% | 22,649 |
| major-snv | CrossMap, BAM | 0.022% | 0.759% | 0.479% | 97.204% | 0.016% | 72.759% | 25.922% | 0.239% | 1.081% | 39,125 |
| major-snv | CrossMap, VCF | – | – | – | – | – | 49.517% | 9.029% | 0.112% | 41.342% | 812,740 |
| major-snv | CrossMap, VCF normalised | – | – | – | – | – | 49.494% | 9.028% | 0.107% | 41.371% | 444,991 |
| major-snv | BCFtools/liftover | – | – | – | – | – | 50.304% | 9.238% | 14.702% | 25.755% | 1,912,276 |
| major-snv | BCFtools/liftover, normalised | – | – | – | – | – | 50.276% | 9.243% | 14.734% | 25.747% | 1,989,498 |
| major-snv | Region re-mapping | 0.005% | 0.231% | 0.000% | 0.000% | 0.257% | 95.595% | 4.226% | 0.033% | 0.146% | 7,809 |
| major | LevioSAM2 | 0.007% | 0.501% | 0.005% | 1.305% | 1.163% | 82.078% | 17.500% | 0.109% | 0.313% | 24,530 |
| major | CrossMap, BAM | 0.026% | 3.374% | 0.450% | 91.739% | 0.021% | 64.984% | 28.728% | 0.375% | 5.913% | 448,388 |
| major | CrossMap, VCF | – | – | – | – | – | 47.982% | 12.056% | 0.143% | 39.819% | 845,745 |
| major | CrossMap, VCF normalised | – | – | – | – | – | 47.963% | 12.052% | 0.138% | 39.848% | 478,774 |
| major | BCFtools/liftover | – | – | – | – | – | 48.564% | 12.221% | 15.594% | 23.621% | 1,957,400 |
| major | BCFtools/liftover, normalised | – | – | – | – | – | 48.541% | 12.239% | 15.630% | 23.591% | 2,069,629 |
| major | Region re-mapping | 0.003% | 0.112% | 0.000% | 0.000% | 0.064% | 97.132% | 2.734% | 0.021% | 0.112% | 5,766 |

**Figure 5.**
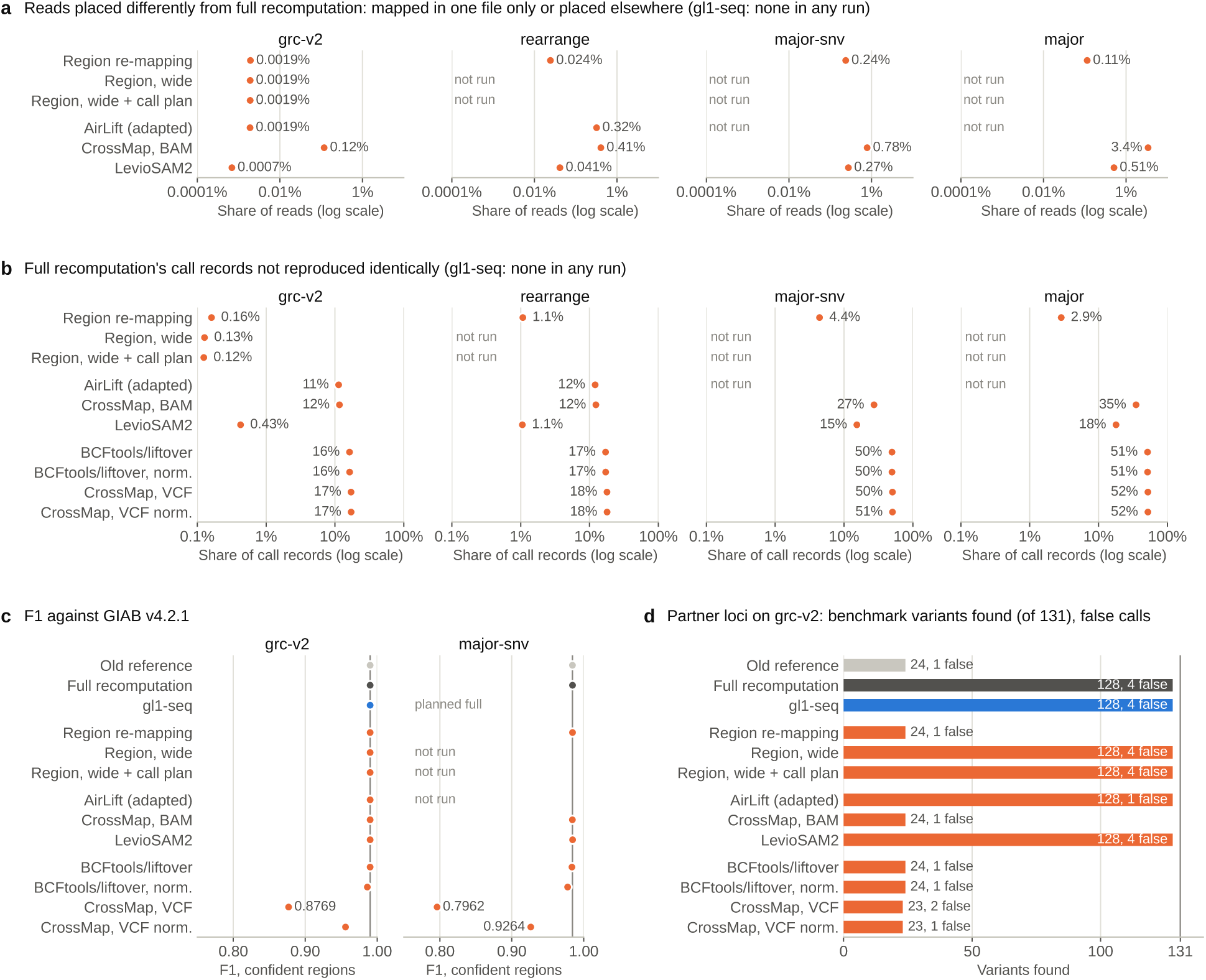
Competing methods are not exact (E1). **a**, Reads placed differently from full recomputation (mapped in one file only or placed elsewhere), by update; log scale. **b**, Full recomputation’s call records not reproduced identically; log scale. gl1-seq’s outputs equalled full recomputation’s in every run and have no point in **a** or **b**. **c**, F1 against GIAB v4.2.1 in the confident regions outside changed bases, for the updates that keep coordinates; the vertical line marks full recomputation. **d**, Benchmark variants found at grc-v2’s partner loci (131 in 10 intervals) and false calls there.

Accuracy and exactness are different properties. AirLift made 1 false call at the partner loci against full recomputation’s 4, yet 67 fewer true and 61 more false calls genome-wide. Wide region re-mapping with gl1-seq’s call planner made 4 fewer false calls than full recomputation genome-wide. An inexact method can tie or slightly beat recomputation on a summary score; only an exact one returns the analysis that recomputation would. BCFtools/liftover on normalised calls scored F1 0.9863, against 0.9902 for the plain lift-over, although both reproduced 99.959% of full recomputation’s alleles. Its output held 68,225 more records, because normalisation splits multi-allelic records, and equal alleles do not imply equal genotypes or haplotypes; we did not diagnose the difference, and report the plain lift-over as the tool’s result. HG002, scored also against GIAB’s benchmark of challenging medically relevant genes [2], showed the same pattern (below).

### Updates that move coordinates, and updates too dense to reuse

The rearrangement moves 200 kb of chr1 by 30 Mb, deletes 20 kb and inserts 5 kb, so the coordinates of everything downstream change. gl1-seq stayed exact under both moving rules but gained little. The stationary rule, which moves a pair only when none of its k-mers lies in a moved piece, re-mapped 53.33% of pairs in 1.76 h (1.10×). The tie-free rule, which also moves pairs whose aligner report shows no tie that matters, re-mapped 29.46% in 1.67 h (1.16×). Only 2,424,513 of the pairs re-mapped for a move or a tie changed in any byte (1.2% of the stationary rule’s, 2.2% of the tie-free rule’s); the rest were re-mapped because the rules could not prove them unchanged. Each rule’s condition is sufficient for reuse, not necessary. These arms used more memory than full recomputation, 40.3 and 41.6 GB against 30.7 GB. The planner’s estimates from the first pairs, 53.367% and 29.460%, held the measured shares within their 95% intervals.

The competing methods were again faster or slower but never exact on the rearrangement. Region re-mapping took 15.6 min (7.43×), placed 0.024% of reads differently and reproduced 98.92% of call records. CrossMap on the BAM file took 32.4 min (3.57×; 0.405% of reads placed differently, 87.63% of records), AirLift (adapted) 43.1 min (2.69×; 0.320%, 87.92%) and LevioSAM2 3.22 h (0.60×; 0.041%, 98.94%). BCFtools/liftover reproduced 99.97% of the alleles and CrossMap on VCF files 81.9%.

The major-allele updates change 23 sequences at every common site, and their certificates are large: 655 and 692 MB, built in 13.6 and 14.5 min and verified in 3.0 and 3.3 min. The zones of the index they change cover 67.5% and 71.4% of the genome, beyond the planner’s cutoff of half; hence gl1-seq planned full recomputation without running a reuse arm: its result on these updates is full recomputation’s, exact by definition, at 1.00× (1.91 and 1.89 h). That figure is per genome: the preparation that every genome on such an update shares, the certificates above and a tile plan exported in 47.1 and 49.4 min, comes on top (Supplementary Table 4). Region re-mapping, the best reuse competitor, confirms that little was to be won: it took 1.04 h on major-snv (1.84×) and 1.89 h on major (1.00×), and still differed from recomputation in 0.236% and 0.114% of reads and 4.4% and 2.9% of call records.

The competing methods drifted further from recomputation as updates grew denser (Figure 5). Across grc-v2, rearrange, major-snv and major, CrossMap on BAM files placed 0.118%, 0.405%, 0.780% and 3.400% of reads differently, and LevioSAM2 reproduced 99.57%, 98.94%, 84.65% and 82.08% of call records while running at 0.60× to 0.49×. BCFtools/liftover reproduced 93.58% of major-snv’s alleles and 91.80% of major’s; it also wrote 1,094,918 and 1,285,779 records with genotype 0/0, old variants where the new reference now carries the sample’s allele. CrossMap on VCF files reproduced 57.7% and 59.3%.

On major-snv, the only dense update scored against GIAB’s benchmark, the update itself barely moved accuracy: F1 rose from 0.9843 on the old reference to 0.9844 after full recomputation. LevioSAM2 scored 0.9845, with 538 more true and 189 more false calls than full recomputation; region re-mapping and CrossMap on BAM files scored 0.9844 and 0.9842; BCFtools/liftover 0.9836; CrossMap on VCF files 0.796 (0.926 on normalised input).

### Where the time goes and what reuse costs

Full recomputation spent 1.75 h of its 1.90 h mapping and sorting and 9.1 min calling. gl1-seq’s update is one streamed step of 13.4 min, which classifies every pair, re-maps the few that need it, merges, and calls each finished sequence while the merge writes the next; the reach check adds 28 s and assembling the VCF file 2.8 s (Figure 3b, Supplementary Table 5). In the 2.7 min after the aligner finished, this step wrote 236 MB/s in requests answered in 1.5 ms and was stalled on the disk 1% of the time. Its busiest thread, the merge’s ordered writer, used 78% of one core: the step is bound by that serial writer, not by the disk, in this run; in the replicate runs (E2, below) the disk answered writes more slowly.

Reuse costs something before any update (Supplementary Table 3). Mapping the original analysis with the reporting build of minimap2 and keeping its reports took 1.83 h, and writing a sidecar 2.6 min, against 1.76 h for stock minimap2 and sort on the same reads: 6.4% more wall time and 2.6% more CPU time in all. The two BAM files were equal record for record (761,718,504 records). Recording the reads’ digest took 93.7 s and computing the reach file of the original calls 77.1 s; with these, the original analysis took 9.6 min (9.1%) longer than stock mapping and sorting. The side files an update reads take 14.12 GB per genome, 40.2% of the 35.12-GB BAM file: chain footprints 8.80 GB, an ordinal sidecar 3.05 GB, read names 1.52 GB and tie reports 0.76 GB; the 14-MB tile plan is shared by every genome on a reference. Preparation shared by every genome on an update took 38.0 s to export the plan and 44.7 s to prepare the zones for grc-v2, 47.1 and 1.2 min for major-snv.

At peak, gl1-seq’s grc-v2 arm used 24.2 GB of memory against 30.6 GB for full recomputation.

**Figure 6.**
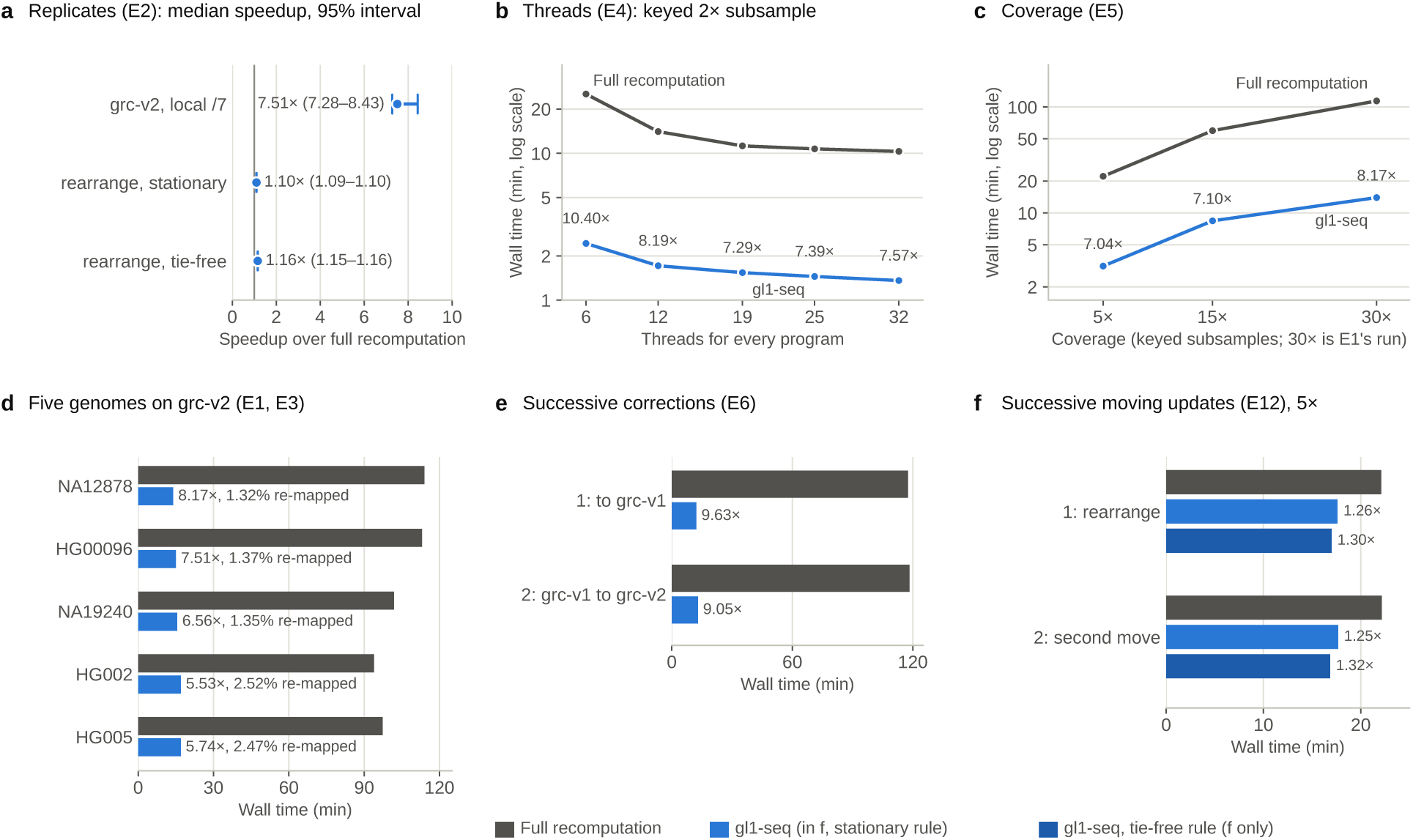
Replicates, scaling and successive updates. **a**, Median speedups over three runs with 95% bootstrap intervals (E2; rearrange’s against its one full recomputation). **b**, Wall time against the thread count of every program on a keyed 2× subsample, with gl1-seq’s speedup at each count (E4). **c**, Wall time against coverage: keyed 5× and 15× subsamples, each with its own original analysis, and E1’s 30× run (E5). **d**, Five genomes updated to grc-v2, with gl1-seq’s speedup and share of pairs re-mapped (E1, E3). **e**, Two successive corrections, the second from the first’s gl1-seq outputs (E6). **f**, Two successive moving updates on the keyed 5× subsample under each moving rule, the second from the first’s gl1-seq outputs (E12). Every gl1-seq run shown was exact.

### Replicates, scaling and successive updates

Replicates, thread counts, coverages and chains of updates changed gl1-seq’s speed but never its exactness (Supplementary Tables 1 and 2, Figure 6).

#### Replicates (E2)

gl1-seq’s default arm on grc-v2 and both moving arms on rearrange ran twice more after E1, and so did full recomputation on grc-v2, which tests the aligner’s own reproducibility. Every run was exact. The three full recomputations gave the same BAM records in the same order and the same VCF records, as did a fourth on the same reference in E6. On grc-v2 gl1-seq took a median of 15.7 min (range 14.0–15.7) and full recomputation 1.96 h (1.90–1.96): a median speedup of 7.51× (95% bootstrap interval 7.28–8.43), with coefficients of variation of 5.3% and 1.5%. The two later gl1-seq runs took 1.7 min longer than E1’s, nearly all of it in the stage after the aligner, where the disk answered each write in 41–43 ms instead of 1.5 ms and the stage was stalled on the disk 21–22% of the time instead of 1%. On rearrange the medians were 1.76 h under the stationary rule and 1.67 h under the tie-free rule (coefficients of variation 0.3% and 0.1%): 1.10× (1.09–1.10) and 1.16× (1.15–1.16) against full recomputation’s single run.

#### Threads and coverage (E4, E5)

On a keyed 2× subsample (25,394,691 pairs), with every program at the same thread count, full recomputation took 25.3 min at 6 threads and 10.3 min at 32, and gl1-seq 2.4 and 1.4 min. The speedup was 10.40× at 6 threads, 8.19× at 12, and 7.29×, 7.39× and 7.57× at 19, 25 and 32 threads, beyond the machine’s 16 cores. Full recomputation’s BAM and VCF records were the same at every thread count. On keyed 5× and 15× subsamples (64,444,522 and 189,537,298 pairs), each with its own original analysis, gl1-seq took 3.1 and 8.4 min against 22.2 and 59.7 min (7.04× and 7.10×), against 8.17× for E1’s run at 30× (7.51×, the median of three runs). At every coverage and thread count gl1-seq re-mapped 1.32% of pairs, and every arm was exact.

#### Successive corrections (E6)

E6 follows a laboratory that adopted GIAB’s first masked release (grc-v1: 798,872 bases in 6 runs) and then the second, updating from its own grc-v1 results. The first step re-mapped 0.43% of pairs and called 11,905 of 583,116 tiles in 12.2 min, against 1.96 h for full recomputation (9.63×). The second started from the first step’s gl1-seq outputs, re-mapped 1.10% and called 7,355 tiles in 13.1 min, against 1.97 h (9.05×). Both steps were exact. The second step’s full recomputation equalled E1’s by digest, so the two successive updates returned exactly what a direct update or recomputation returns.

#### Successive moving updates (E12)

On a keyed 17% subsample (64,444,522 pairs), the rearrangement was followed by a second one, reached from the first’s gl1-seq outputs under the same moving rule. The first step re-mapped 53.3% of pairs under the stationary rule and 29.5% under the tie-free rule, in 17.6 and 17.0 min against 22.1 min for full recomputation (1.26× and 1.30×). The second re-mapped 53.2% and 29.5% in 17.7 and 16.8 min against 22.2 min (1.25× and 1.32×), although the pairs the first step re-mapped carry no tie report into the second. All four steps were exact (Supplementary Table 2, Figure 6f).

### Five genomes and two assemblies

gl1-seq was exact on each of four further genomes updated to grc-v2 (E3; Table 4, Figure 6d). It took 15.1 and 15.5 min against 1.88 and 1.70 h for full recomputation on HG00096 and NA19240, from the same 1000 Genomes collection as NA12878 (7.51× and 6.56×), and 17.0 min against 1.57 and 1.62 h on HG002 and HG005 (5.53× and 5.74×). The reads of the two GIAB genomes come from a public PCR-free NovaSeq data set [26], and more of their pairs lay near the update’s changes: gl1-seq re-mapped 2.52% and 2.47% of them, against 1.32–1.37% for the three 1000 Genomes samples, and called about three times as many tiles. On a second assembly, NA12878 aligned to T2T-CHM13v2.0 was updated to its analysis set with chrY’s pseudoautosomal regions masked [3, 27] (E11). With the same engine, rules and tools as on GRCh38, gl1-seq re-mapped 1.38% of pairs and called 34,485 of 612,344 tiles in 22.9 min against 2.33 h (6.11×), and was exact.

On HG002 every competing method but CrossMap on BAM files ran again, and none was exact. Region re-mapping took 6.8 min (13.7×) and reproduced 99.60% of full recomputation’s call records, or 99.63% when widened to the partner loci, with or without gl1-seq’s call planner. LevioSAM2 took 3.35 h (0.47×) and reproduced 99.35%, and AirLift (adapted) 47.0 min (2.00×) and 66.51%. BCFtools/liftover reproduced 99.96% of full recomputation’s alleles after normalisation but 83.62% of its records as written, and CrossMap on the VCF file 82.07% of the alleles.

HG002 is the genome covered by GIAB’s benchmark of challenging medically relevant genes (CMRG) [2], whose confident regions include four of grc-v2’s partner loci, around genes including KCNE1, CBS, U2AF1 and CRYAA, with 162 benchmark variants. On the old reference 22 of them were called (13.6% recall), with 12 false calls. After full recomputation 158 were called (97.5%), with 5 false calls, and gl1-seq’s calls were the same (Supplementary Table 9, Figure 7). Around CBS, U2AF1 and CRYAA the old analysis found 1 of 61 variants, with 10 false calls, and the updated analysis 59. LevioSAM2 and wide region re-mapping found the same 59 there and adapted AirLift 58; over the four loci, all three found 158 of the 162, as full recomputation did. The lift-over tools and narrow region re-mapping kept the old analysis’ 22 and its 12 false calls. Against v4.2.1 the partner loci gave the same picture on both GIAB genomes: recall rose from 13.7% to 96.0% on HG002 (372 variants) and from 27.8% to 99.2% on HG005 (266), with gl1-seq equal to full recomputation.

### CRAM archives

Large archives distribute alignments as CRAM files rather than FASTQ files [28, 29]. Written as CRAM, NA12878’s 35.1-GB BAM file took 12.5 GB in version 3.0 and 10.3 GB in version 3.1, each written in 2.5 min and read in 1.6–1.8 min, and both gave back the original’s 761,718,504 records in order, checked by their ordered digest (E10; Table 5, Figure 8). An archive can keep the CRAM file alone and rebuild the reads when needed, as full recomputation does here; keeping gl1-seq’s side files as well raises it from 12.5 to 26.7 GB per genome (113% more) in exchange for faster updates, and an archive that also keeps the FASTQ files holds 72.0 GB. An update also reads the previous analysis’ calls, a 0.92-GB VCF file in this layout. From the CRAM file and the side files, gl1-seq decodes and restores the BAM file, checked against the original’s digest, reads the pairs back from the alignment, checked against the reads’ digest, and writes CRAM: 50.2 min from CRAM to CRAM, against 2.28 h for full recomputation, which rebuilds the FASTQ files with samtools collate and fastq (2.73×). Both updated analyses were exact: their alignment records, digested in order before CRAM encoding, and their calls equalled E1’s full recomputation. The CRAM files written from those records were not decoded and digested again; the round trips above show samtools giving back the original’s records from CRAM, but this campaign did not check that last step. Decoding the archive and reading the pairs back from it cost gl1-seq more than reading FASTQ files, so the speedup is about a third of that on FASTQ input.

**Table 4.** Four further genomes and a second assembly (E3, E11). Each genome updated to grc-v2 by full recomputation and gl1-seq; on HG002 every competing method ran too, CrossMap on BAM files excepted. NA12878 on T2T-CHM13v2.0 updated to its analysis set with chrY’s pseudoautosomal regions masked (E11). Calls identical: full recomputation’s VCF records reproduced identically. F1 by rtg vcfeval against GIAB v4.2.1. Partner loci: benchmark variants found at the true copies of the masked false duplications, against v4.2.1 and against CMRG [2].

| **Genome** | **Arm** | **Wall** | **Speedup** | **Exact / reads placed differently** | **Calls identical** | **F1 vs v4.2.1** | **Partner loci, v4.2.1** | **Partner loci, CMRG** |
|---|---|---|---|---|---|---|---|---|
| HG002 | Old reference | – | – | – | – | 0.9858 | 51 of 372 | 22 of 162 |
| HG002 | Full recomputation | 1.57 h | 1.00× | baseline | – | 0.9858 | 357 of 372 | 158 of 162 |
| HG002 | gl1-seq | 17.0 min | 5.53× | exact | 100% | 0.9858 | 357 of 372 | 158 of 162 |
| HG002 | LevioSAM2 | 3.35 h | 0.47× | 0.002% | 99.35% | 0.9858 | 357 of 372 | 158 of 162 |
| HG002 | AirLift (adapted) | 47.0 min | 2.00× | 0.009% | 66.51% | 0.9858 | 355 of 372 | 158 of 162 |
| HG002 | CrossMap, VCF | 50.3 s | 112× | – | 82.77% | 0.8662 | 50 of 372 | 22 of 162 |
| HG002 | CrossMap, VCF normalised | 1.2 min | 80.0× | – | 82.72% | 0.9500 | 50 of 372 | 22 of 162 |
| HG002 | BCFtools/liftover | 26.2 s | 215× | – | 83.62% | 0.9858 | 51 of 372 | 22 of 162 |
| HG002 | BCFtools/liftover, normalised | 1.1 min | 86.9× | – | 83.56% | 0.9814 | 51 of 372 | 22 of 162 |
| HG002 | Region re-mapping | 6.8 min | 13.7× | 0.009% | 99.60% | 0.9858 | 51 of 372 | 22 of 162 |
| HG002 | Region re-mapping, wide | 6.8 min | 13.9× | 0.009% | 99.63% | 0.9858 | 357 of 372 | 158 of 162 |
| HG002 | Region re-mapping, wide + call plan | 7.3 min | 12.9× | 0.009% | 99.63% | 0.9858 | 357 of 372 | 158 of 162 |
| HG005 | Old reference | – | – | – | – | 0.9875 | 74 of 266 | – |
| HG005 | Full recomputation | 1.62 h | 1.00× | baseline | – | 0.9875 | 264 of 266 | – |
| HG005 | gl1-seq | 17.0 min | 5.74× | exact | 100% | 0.9875 | 264 of 266 | – |
| HG00096 | Full recomputation | 1.88 h | 1.00× | baseline | – | – | – | – |
| HG00096 | gl1-seq | 15.1 min | 7.51× | exact | 100% | – | – | – |
| NA19240 | Full recomputation | 1.70 h | 1.00× | baseline | – | – | – | – |
| NA19240 | gl1-seq | 15.5 min | 6.56× | exact | 100% | – | – | – |
| NA12878, T2T-CHM13 | Full recomputation | 2.33 h | 1.00× | baseline | – | – | – | – |
| NA12878, T2T-CHM13 | gl1-seq | 22.9 min | 6.11× | exact | 100% | – | – | – |

**Figure 7.**
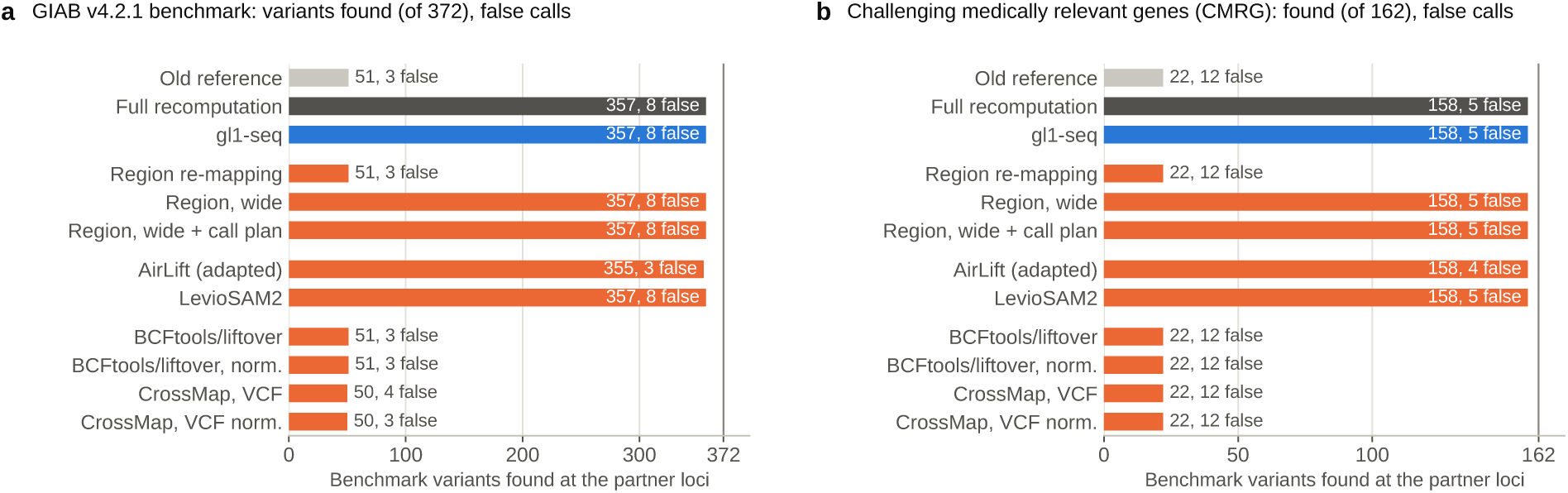
Medically relevant genes at the partner loci (E3; HG002, grc-v2). Benchmark variants found at the true copies of grc-v2’s masked false duplications, and false calls there, against GIAB’s v4.2.1 benchmark (**a**; 372 variants) and its benchmark of challenging medically relevant genes (**b**; CMRG, 162 variants), for the old reference, full recomputation, gl1-seq and each competing method.

**Table 5.** A CRAM archive (E10; NA12878 30×). The original analysis’ BAM file written as CRAM by samtools 1.21 (NM and MD kept as they are) and read back: both versions gave back the original’s 761,718,504 records in order, checked by their ordered digest. Then grc-v2 from CRAM to CRAM. Exact: the updated alignment records, digested in order before CRAM encoding, and the calls equal E1’s full recomputation; the CRAM files written from them were not decoded and checked again. Per genome, an archive keeps 12.5 GB as CRAM alone, 26.7 GB as CRAM plus gl1-seq’s side files (an update also reads the previous calls, 0.92 GB as VCF), 72.0 GB with the FASTQ files and 108.7 GB in E1’s layout (BAM, FASTQ files and side files).

| **Format** | **Size** | **Of the BAM** | **Write** | **Write CPU** | **Read** | **Read CPU** |
|---|---|---|---|---|---|---|
| BAM | 35.1 GB | 100% | – | – | – | – |
| CRAM 3.0 | 12.5 GB | 35.7% | 2.5 min | 32.9 min | 1.8 min | 14.3 min |
| CRAM 3.1 | 10.3 GB | 29.2% | 2.5 min | 38.6 min | 1.6 min | 10.1 min |
| **Arm, CRAM to CRAM** | **Wall** | **CPU** | **Reading the archive** | **Writing CRAM** | **Exact** | **Speedup** |
| gl1-seq: CRAM decoded and restored (checked by digest), pairs read from the alignment (checked by the reads’ digest) | 50.2 min | 7.62 h | 5.8 min | 3.5 min | yes | 2.73× |
| Full recomputation: FASTQ files rebuilt with samtools collate and fastq | 2.28 h | 57.09 h | 18.3 min | 2.4 min | yes | 1.00× |

**Figure 8.**
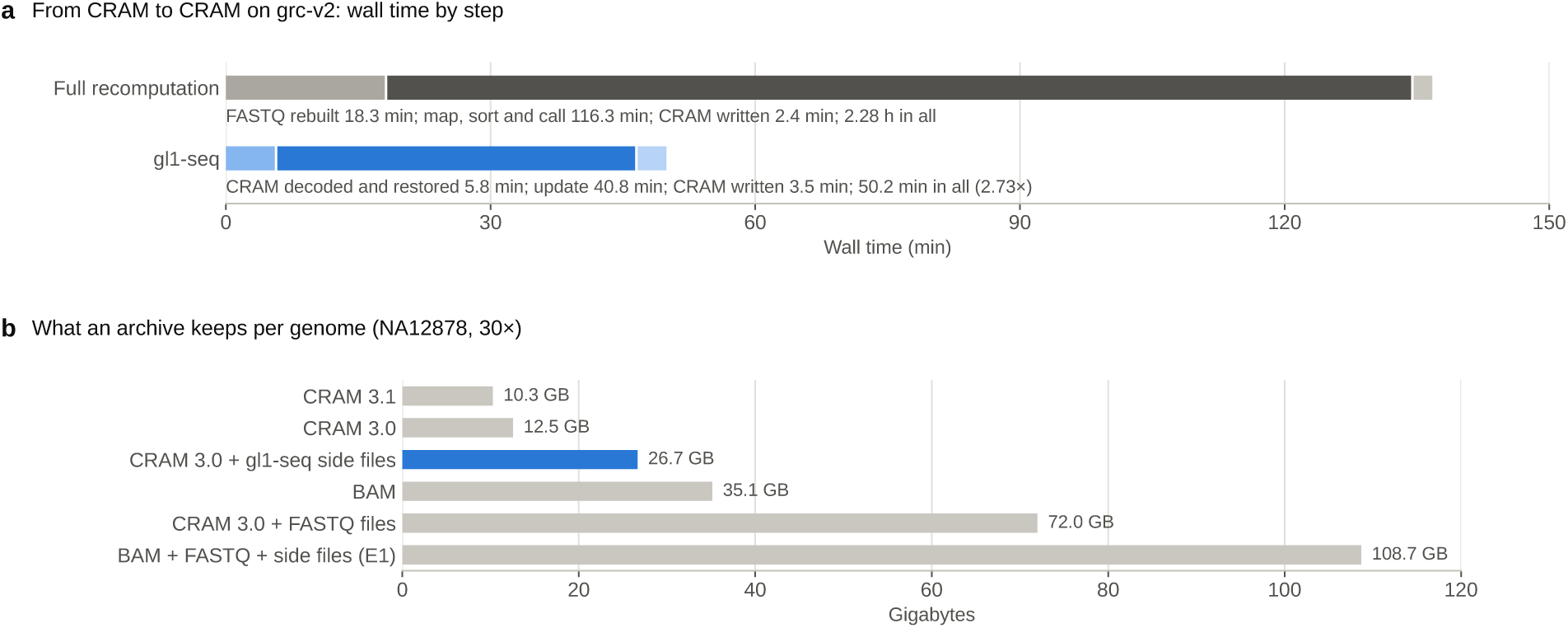
Updating a CRAM archive (E10; NA12878 30×, grc-v2). **a**, Wall time from CRAM to CRAM by step: reading the archive (the FASTQ files rebuilt for full recomputation; the CRAM file decoded and restored, checked by digest, for gl1-seq), the update, and writing CRAM. Both updated analyses equal E1’s full recomputation, checked on their alignment records before CRAM encoding and on their calls; the CRAM files written from them were not decoded and checked again. **b**, Storage per genome for the forms an archive can keep.

### Updates built to break reuse

E7 built 200 synthetic references of 3 Mb to stress reuse, with repeat families at several divergences, segmental duplications, tandem arrays and runs of N, G and C. Each received an update with the edits hardest for reuse, alone or mixed: masking one copy of a duplication, substitutions and indels inside repeats, a moved block, a duplicated block and a deleted repeat copy. Each was read by 150,000 simulated pairs, 3% of them with a short insert, adapter and poly-G tail. gl1-seq ran 467 times on these cases, under the local, vanish and block rules where coordinates stayed and under both moving rules where they moved, and every run was exact. These references were called in tiles of about 100 kb, 26 to 38 per reference, so the suite tests the reuse of alignments far more than the reuse of calls: its runs kept the calls of 2,861 of 14,635 tiles, and 130 of the 467 kept none. Under the local rule gl1-seq re-mapped a mean of 3.4% of pairs on substitutions; on mixed updates, which move coordinates, it re-mapped 85% under the stationary rule and 16% under the tie-free rule. Targeted cases aimed at the assumptions of single rules. The cases for the caller ran at the campaign’s 5-kb tiles and are the direct test of its reach check. An indel at the start of a 12-kb A-rich tract, interrupted every 11–20 bases, makes BCFtools write a REF allele that runs to the tract’s end; an update 3.9–6.7 kb beyond the indel’s tile, inside that reach, was a substitution, a mask or an insertion. With the reach check every such case was exact, as were seeds at the aligner’s occurrence filter and chains of two updates, an insertion then a deletion and a mask then an insertion, under both moving rules: 44 of 44 cases that must be exact. With the reach check switched off, the calls differed from full recomputation’s in 15 of 21 cases, which is what the check is for.

**Table 6.**
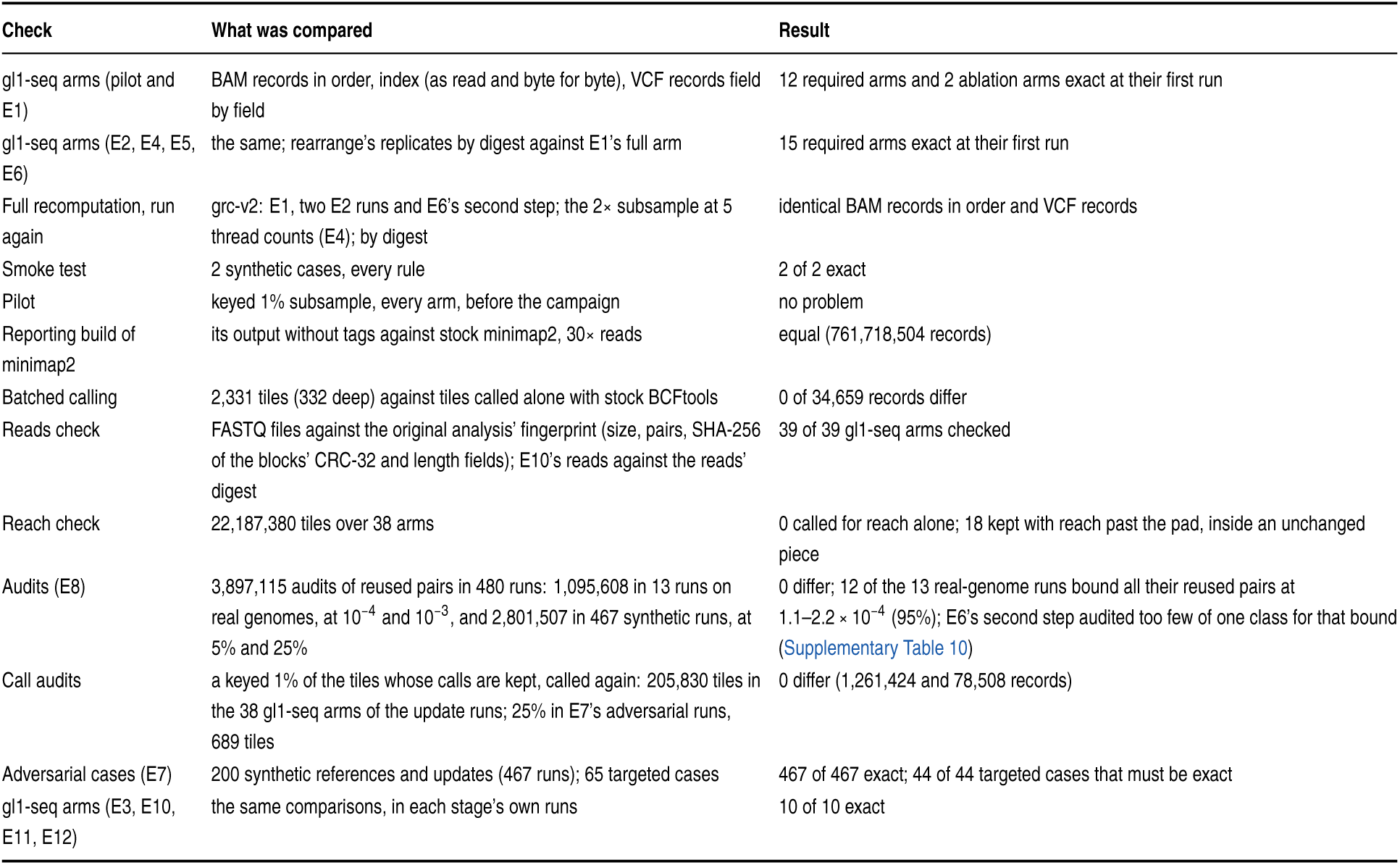
Correctness evidence.

| **Check** | **What was compared** | **Result** |
|---|---|---|
| gl1-seq arms (pilot and E1) | BAM records in order, index (as read and byte for byte), VCF records field by field | 12 required arms and 2 ablation arms exact at their first run |
| gl1-seq arms (E2, E4, E5, E6) | the same; rearrange’s replicates by digest against E1’s full arm | 15 required arms exact at their first run |
| Full recomputation, run again | grc-v2: E1, two E2 runs and E6’s second step; the 2× subsample at 5 thread counts (E4); by digest | identical BAM records in order and VCF records |
| Smoke test | 2 synthetic cases, every rule | 2 of 2 exact |
| Pilot | keyed 1% subsample, every arm, before the campaign | no problem |
| Reporting build of minimap2 | its output without tags against stock minimap2, 30× reads | equal (761,718,504 records) |
| Batched calling | 2,331 tiles (332 deep) against tiles called alone with stock BCFtools | 0 of 34,659 records differ |
| Reads check | FASTQ files against the original analysis’ fingerprint (size, pairs, SHA-256 of the blocks’ CRC-32 and length fields); E10’s reads against the reads’ digest | 39 of 39 gl1-seq arms checked |
| Reach check | 22,187,380 tiles over 38 arms | 0 called for reach alone; 18 kept with reach past the pad, inside an unchanged piece |
| Audits (E8) | 3,897,115 audits of reused pairs in 480 runs: 1,095,608 in 13 runs on real genomes, at 10<sup>−4</sup> and 10<sup>−3</sup>, and 2,801,507 in 467 synthetic runs, at 5% and 25% | 0 differ; 12 of the 13 real-genome runs bound all their reused pairs at 1.1–2.2 × 10<sup>−4</sup> (95%); E6’s second step audited too few of one class for that bound (Supplementary Table 10) |
| Call audits | a keyed 1% of the tiles whose calls are kept, called again: 205,830 tiles in the 38 gl1-seq arms of the update runs; 25% in E7’s adversarial runs, 689 tiles | 0 differ (1,261,424 and 78,508 records) |
| Adversarial cases (E7) | 200 synthetic references and updates (467 runs); 65 targeted cases | 467 of 467 exact; 44 of 44 targeted cases that must be exact |
| gl1-seq arms (E3, E10, E11, E12) | the same comparisons, in each stage’s own runs | 10 of 10 exact |

### Correctness evidence

In the campaign’s 29 update runs, every gl1-seq arm was exact on its first run: the 36 that must be exact and the 2 ablation arms without the reach check. No arm failed, and no result was confirmed or run again; the update from CRAM (E10) was exact as well. An arm counts as exact only when its BAM records equal full recomputation’s one by one, its index equals samtools’ index of the same file both as readers use it and byte for byte, and its call records equal full recomputation’s field by field (Table 6). The BAM files are compared as records: their compressed bytes were not compared with full recomputation’s.

The checks around the arms held too. The reporting build of minimap2 gave stock minimap2’s output once its tags were removed, on the full read set (761,718,504 records) and in both synthetic smoke cases. Calling many tiles per process gave the same records as calling each tile alone: 2,331 tiles were compared line by line, 332 of them with a column deeper than 255 reads, and none of their 34,659 records differed. Before deciding anything, all 38 gl1-seq arms of the update runs checked their FASTQ files against the original analysis’ record of them: each file’s size, the number of pairs and a SHA-256 over its compressed blocks’ CRC-32 and length fields. This fingerprint guards against a wrong or damaged file but cannot show that the files hold the reads mapped: CRC-32 values can be matched by construction, so it does not bind the reads’ content as the read-pair digest does. The update from CRAM checked its decoded alignment against the original’s ordered digest, and the read pairs it gave back from that alignment against a digest of the FASTQ files’ reads. Across those 38 arms, 22,187,380 tiles were planned; none had to be called for its reach alone, and 18 were kept whose reach passed their pad inside an unchanged piece.

The audits re-mapped 1,095,608 reused pairs in the 13 runs on real genomes that E8 counts as distinct trials, 364,502 in the class sampled at 10^−4^ and 731,106 in the class sampled at 10^−3^, and 2,801,507 in the 467 adversarial runs, which sample the two classes at 5% and 25%: 3,897,115 audits in all (E8). None differed. Twelve of the 13 runs bound wrong reuse among all their own reused pairs at 1.1 × 10^−4^ to 2.2 × 10^−4^ (one-sided, 95%), with no assumption about any other run. The thirteenth, E6’s second step, audited 19,555 of its 50,785,843 reused pairs of the second class, 0.039% where the class’s rate implies 0.1%. None of the 19,555 differed, but the campaign’s records do not show which pairs that audit could draw, so no bound is given for the class or for all the run’s reused pairs until that population is established, as for the tie-free rule on E12’s second step; its output, compared in full with recomputation’s, was exact. We draw no bound pooled over these runs, because their audits are not independent: one keyed hash draws the audited pairs in every run, so runs on one genome audit overlapping pairs, and the five rules on NA12878’s grc-v2 update audit the same 28,957 pairs of the first class. The five genomes on grc-v2 share no pairs; pooled, their audits bound the two classes at 2.1 × 10^−5^ and 7.7 × 10^−6^, if each class has one failure rate across genomes. E8 leaves out 25 further audited runs. Twenty-two repeat a counted run’s audits: the replicates, the thread counts, the other coverages, the pilot and E12’s first step. A subsample is drawn with the audit’s keyed hash, so it contains every pair its full run audits and audits it again, at the two rates divided by its fraction, and its bounds equal the full run’s. The other three, the second assembly and the two rules of E12’s second step, are distinct trials outside E8’s design. None of the 25 runs’ audits differed. The calls were audited too: every update run called a keyed 1% of its kept tiles again, and none of the 205,830 tiles so audited in the 38 gl1-seq arms (1,261,424 records) differed from the kept calls, nor did any of the 689 tiles (78,508 records) audited at 25% in the adversarial runs. Supplementary Table 10 gives every run’s class sizes, audits and bounds.

### A reference genome and twelve genomes on a public ledger

Because an identifier is computed from content, and a certificate is checked against identifiers without the sequences, reference versions can be published where no single party can change them once written. As a pilot, chromosome 21 of GRCh38 and the same chromosome of 12 open-access genomes were written to the state of GenesisL1, an Ethereum-compatible public chain [30], on 16 November 2026 (Methods; Supplementary Table 11). The reference, 46,709,983 bases, is stored as its gl1-seq tree, 9,966 content-defined leaves at 2 bits a base, with layers that hold its soft-masked repeats, its G+C content, the 1,133 genes of GENCODE release 50 with their transcripts, and 212 reviewed UniProt proteins. The genomes are four parent–child trios selected from the 1000 Genomes 30× phased panel [23]. Each genome is stored as two haplotype deltas, the edits that turn the reference into each haplotype, sorted by position, and a manifest that records the identifier of each rebuilt haplotype and its edits by class: 1,061,834 edits in all (872,046 substitutions, 89,617 insertions, 91,587 deletions and 8,584 complex edits), 81,872 to 104,677 per genome. Alleles that the panel gives as symbolic structural variants, and alleles that overlap an earlier one on the same haplotype, were left out and counted. The 71,219 objects took 26.8 MB of contract state and 554 L1 in transaction fees.

The store contract computes each object’s identifier from its bytes, checks its framing and accepts a node only after its children, so every stored identifier heads a complete tree, and the registry fixes an entry’s records (an assembly’s sequences, a genome’s manifest) once a curator adds it, while the entry’s status and an assembly’s list of layers can still be changed (Methods). Canonical form, which would cost about four times as much to check on chain, is checked by readers: a haplotype or the reference rebuilt from its bases must give the identifier on record. Because a delta is sorted, a reader finds the edits of a region by interpolation search and reads only the pages that hold them, so a gene can be compared across all twelve genomes, each variant named in HGVS with its Sequence Ontology consequence, from the chain or from a verified local copy. Only open-access genomes were written, because chain state cannot be erased; for private or controlled-access genomes the release keeps the data with its custodian and puts on chain only salted commitments to records of it, which without their salts reveal nothing about the records (Methods).

On 26 and 27 November 2026, after campaign v62, release 5.11.19 wrote the whole reference and the same 12 genomes to the same two contracts: GRCh38’s no-alt analysis set without chrEBV, 194 sequences and 3,099,750,718 bases, with the 78,733 genes and 644,292 transcripts of GENCODE release 50 and 19,442 reviewed UniProt proteins, and the genomes, over chromosomes 1 to 22 and X, as 548 haplotype deltas holding 76,651,940 edits (62,654,842 substitutions, 6,598,338 insertions, 6,814,636 deletions and 584,124 complex edits). The deltas carry each donor’s panel alleles retained after the exclusions above, not complete assemblies of the donors. A father’s chrX is stored as one haplotype, so his heterozygous genotypes on chrX, all of them in the pseudoautosomal regions shared with chrY, were left out and counted: 26,484 in the four fathers. The 5,197,563 objects, 2,016 MB, cost 40,409 L1 in transaction fees. Read back from the chain on 27 November, every object’s entry in the store matched the pack, and 2,001 objects read in full equalled their bytes (Methods; Data availability).

## Discussion

For a pinned minimap2 and tiled BCFtools pipeline, gl1-seq updated analyses to new references and returned exactly what full recomputation returned in every run measured, in a fraction of the time when the update was local. On GIAB’s masked GRCh38 it took a median of 15.7 min instead of 1.96 h for a 30× genome over three runs, and on five genomes and two assemblies its alignments and calls equalled recomputation’s in every run: 17.2 billion alignment records and 148 million calls without a difference. Across the ten whole-genome update runs that kept coordinates, replicates included, gl1-seq used 61 CPU-hours and 0.24 kWh of processor energy where full recomputation used 536 CPU-hours and 1.89 kWh. The competing methods were faster in some configurations, but none was exact, and their differences grew with the size of the update: from 0.12% of call records for region re-mapping on a local correction to about half for lift-over of calls on dense updates. Exactness matters because an approximation can miss what an update was made for, and when it does not, it cannot show that it did not. The masked GRCh38 exists to move reads from falsely duplicated copies to their true loci. Methods that moved old calls or alignments without re-mapping them, and region re-mapping confined to the changed regions, kept the old reference’s 18% recall there, against 98% after recomputation. LevioSAM2, AirLift and wide region re-mapping recovered the update’s benefit at these loci, but not recomputation’s calls: on HG002’s medically relevant genes AirLift found 158 of 162 variants, as recomputation did, yet 89 of 90 in the interval around KCNE1, where recomputation found 88, and 58 of 61 around CBS, U2AF1 and CRYAA, where it found 59 (Supplementary Table 9). Equal recall can hide different variant sets, and a laboratory that updates by approximation cannot say which of its results changed or by how much. With gl1-seq a laboratory reuses only the results that satisfy the reuse rules, recomputes all the others, and can show the evidence: the verified certificates, the check of the reads and every run’s audits. Audits bound the rate of wrong reuse among a run’s reused pairs; they cannot show that none was wrong, which in this benchmark the full comparisons show. Analyses of one cohort updated at different times stay comparable, because each equals its recomputation.

Exactness has a price, and the benchmark measures it end to end. On the masked GRCh38, region re-mapping widened to the partner loci, with gl1-seq’s call planner, was twice as fast as gl1-seq, and on the rearrangement region re-mapping was six times as fast, with 0.12% and 1.1% of call records differing. The comparison does not isolate what exactness costs in re-mapped pairs: the regional arm also called fewer tiles (2,815 against 17,718) and audited none. gl1-seq re-mapped 18 times more pairs than actually changed; its sharper rule re-mapped eight times fewer pairs but took the same time. What now bounds the speedup is not the decision rule but the pass that reads every pair and the merge’s writing: its serial writer used 78% of one core in E1’s run, and in the replicates the stage waited on slower disk writes. Both are engineering limits: stored sketches could spare the read pass, and the merge could write sequences in parallel.

The method has limits. Updates that touch most of the genome leave nothing to reuse; the planner recognises them before mapping and runs full recomputation, as it did for both major-allele updates. Updates that move coordinates gain little, because a pair must be re-mapped unless the moving rules prove its output unchanged. Reuse of the aligner and the caller rests on properties of specific versions, minimap2 2.28 and BCFtools 1.21, derived from their source and tested in every run, not proven for every input; another version or another tool needs its contract derived again, as BWA-MEM showed when ties were keyed on read order (Supplementary Note 2). Exactness is equality with one declared pipeline, whose tiles are called by a BCFtools build that resets the caller’s state before each tile, not with every pipeline that uses these tools. The original analysis must be made with the reporting build and keep side files: 9.6 min more wall time for NA12878, with the reads’ digest and the reach file, and 14.1 GB per genome, which more than doubles an archive that keeps CRAM files alone (12.5 GB of CRAM to 26.7 GB of CRAM and side files; an update also reads the previous calls, a 0.92-GB VCF file in this layout). Genomes with more reads near an update’s changes gain less: on the two NovaSeq genomes gl1-seq re-mapped twice the share and ran 5.5–5.7 times faster rather than 6.6–8.2 times, and from CRAM archives, where it must read the pairs back from the alignment, 2.7 times faster. Exactness also does not improve accuracy: on the benchmark gl1-seq was as accurate as recomputation and no more, and wide region re-mapping, given the partner loci of the masked copies, was as accurate in half the time. The second assembly tested a correction within T2T-CHM13, not a migration from GRCh38 to it. NA12878 supplies 35 of the 39 runs compared with full recomputation, counting repeats, subsamples and alternative rules; the case for other genomes rests on four further donors, two sequencing data sets and the classes of edit tested, and the evidence is strongest for local corrections under the pinned minimap2 and tiled BCFtools pipeline. The engine as released also needs the two references to hold the same sequences, by name and in order, with one certificate of one input for each changed sequence, so an update that adds, removes, renames or reorders sequences, or moves sequence between them, as a migration between assemblies does, is outside it; the certificate format itself allows several inputs. The rules were developed over earlier campaigns that used grc-v2 and NA12878, and an update and genomes chosen after the rules were frozen would test them more independently than v62 does.

All benchmark measurements come from one machine. Three runs of each replicated arm varied by 0.1–5.3% in wall time (coefficient of variation), and exactness held across five genomes from two sequencing collections, two assemblies, coverages from 2× to 30× and thread counts from 6 to 32. Other machines, aligners and callers remain to be measured.

Certificates could become the unit in which reference changes are published. A release shipped with its certificates would let every laboratory verify what changed and update its archive incrementally, and content identifiers interoperate with GA4GH refget [15] and sequence collections [31]. Publishing identifiers on a public ledger, as gl1-seq has done for GRCh38 and twelve public genomes, gives every version an anamnesis that no single party can rewrite, and certificates can be published beside them. An identifier binds content, not its biological correctness or its authorship, and a registry’s curators still decide which entries it lists.

## Methods

### Sequence identifiers, certificates and updates

A sequence is encoded under a profile (DNA, RNA, protein or text) and cut into leaves at content-defined boundaries, where a k-mer hash meets a condition; internal nodes group their children by content at every level, and every node is hashed with Keccak-256 under a domain tag. With minimum leaf length at least k, no boundary reads a symbol outside its leaf, so each object proves its own canonical form from its bytes and one bit, and local validity of every object implies that the whole tree is canonical (Supplementary Note 1, Theorems 2 and 3). The root hash is the sequence’s identifier; distinct sequences have distinct identifiers unless Keccak-256 collides (Theorem 1).

A splice certificate states an output sequence as a list of pieces, each a copied range of an input sequence or literal symbols, and carries the tree objects around each seam. Verification recomputes the output’s root from the input identifiers, the seam objects and the literals; if the inputs are canonical trees, an accepted certificate proves that the output is exactly the concatenation of its pieces (Theorem 6). An input is canonical when gl1-seq built it or a reader checked it once, and its identifier binds the sequence’s profile, format version and length to the tree’s top hash. Certificates are written in a compact binary form whose decoding is checked to give the certificate it encodes.

A documented update is the difference between two published FASTA files, found base by base and checked against the publisher’s own list of intervals. For grc-v2 the old reference was GRCh38’s no-alt analysis set (GCA_000001405.15) and the new one GIAB’s analysis set with the GRC exclusions masked, second release; the difference, 12 runs and 1,237,765 bases set to N, matched the 12 listed intervals base for base. A constructed update is made from public data and is not a published reference release. rearrange moves a 200-kb block of chr1 30 Mb downstream (from position 50,000,000), deletes 20 kb and inserts 5 kb of new sequence. major-snv and major take every site of the 1000 Genomes 30× panel with an alternative allele frequency above 0.5 (from AC/AN where AF is absent), skipping sites that overlap the previous one or whose REF does not match the reference, as substitutions only or with indels. Certificates were built sequence by sequence with the splice engine, read back from the written file and verified holding nothing but the certificate; their sizes and times are in Supplementary Table 4.

The zones of an update are the stretches of each reference whose index entries the update can change: every changed base and seam with the k-mer and minimizer-window context around it, in both coordinate systems. They covered 0.04% of the genome for grc-v2, under 0.01% for rearrange, 67.5% for major-snv and 71.4% for major.

### Alignment reuse

The original analysis maps the reads with minimap2 2.28-r1209 and the short-read preset (k = 21, w = 11) in a reporting build (2.28-r1209-gsq-ht4 and -ht5). Per pair, the build reports the spans of the chains that minimap2 kept for alignment (footprints), whether its re-chaining pass ran, and the points where its result could depend on an order among equal candidates (ties). The reports are written as tags; with the tags removed, the output equals stock minimap2’s, which the campaign checks on the full read set against a control run of stock minimap2 and samtools sort. The original analysis also records a digest over every pair’s name, bases and qualities (BLAKE2b-256 per batch, then SHA-256), the number of pairs, and each FASTQ file’s size and fingerprint: for a BGZF file the SHA-256 of its blocks’ CRC-32 and length fields, which decompression checks anyway, and for an uncompressed file the SHA-256 of its bytes.

An update first checks the reads it is given against that record, then classifies every pair once. On FASTQ input it compares the files’ sizes and fingerprints and the number of pairs; on pairs read back from an alignment (E10), their digest. A BGZF fingerprint is not collision-resistant, since CRC-32 values can be matched by construction, so it detects a wrong or damaged file but not one altered on purpose, and reuse assumes that the files are the ones the original analysis mapped. Every FASTQ file of the real-read arms was BGZF; the synthetic runs read uncompressed ones. Checking the read-pair digest on FASTQ input as well would bind reuse to the reads’ content; its cost was not measured. For each read the update computes the candidate minimizers, a superset of those minimap2’s sketch emits, checked against minimap2’s own code. The default rule, align/minimap2-sr/7 (local), re-maps a pair only when a candidate stored by either index in a zone could take part in a chain near a change: occurrences within chaining distance of another (cluster), a changed count crossing a seed filter’s threshold (standing), or two anchors at one position while an occurrence list changes (duplicate). Where minimap2’s ordering of tied anchors matters, the rule replays minimap2’s seed merge in both runs. The coarser rules re-map every pair with a candidate in a zone (/3, block), or also reuse pairs whose candidates the new index only lost in a zone when the original mapping’s footprints show the lost anchors could not have mattered (/4, vanish). The finer rule /8 replays minimap2’s chaining and chain_post in both runs for the pairs /7 re-maps for clusters or duplicates, and reuses a pair when the regions that go on to alignment are the same.

When an update moves coordinates, a reusable pair is moved through its piece by one of two rules. The stationary rule moves it only when none of its k-mers lies in a piece copied to another position (Proposition 22, derived from minimap2’s source). The tie-free rule also moves it when the original mapping’s tie report is clear of every condition that matters under the certificate (Proposition 21; a condition the aligner reports about its own run). Hashes stored more than 5,000 times by both indexes are exempt from the zone test and the moving rules. minimap2 treats such a hash alike in both runs: it filters it, except that a read whose only matching seed is such a hash keeps that seed, and because a reused pair has the same number of matching seeds in both runs, the exception applies in both or in neither (Supplementary Note 3; E7’s seed-filter cases test it).

Re-mapped pairs are aligned by stock minimap2 2.28 with the same command and index as full recomputation. The merge (gl1-seq engine 5.8.0) writes the reused pairs’ old records, moved through the certificate, and the re-mapped pairs’ new records in samtools sort’s order, by coordinate and strand with ties in the pairs’ original order, which the ordinal sidecar records, so that the output equals full recomputation’s record for record and in order. Compressed (BGZF) blocks whose records are unchanged are copied as they are; others are compressed again and checked by inflating them. The engine writes the BAM index itself.

Every run audits its reuse. A keyed hash chooses reused pairs to re-map in two classes: pairs with no listed minimizer, at a rate of 10^−4^, and pairs in which a listed minimizer occurs, at 10^−3^; the synthetic runs of E7 sample them at 5% and 25%. Each audited pair’s records are compared with its reused records as a multiset; a difference fails the run. The keyed subsamples (the pilot, E4, E5 and E12) are drawn with the same hash, so a subsample at fraction f audits the pairs its full run audits, which within its own reads is a rate 1/f times higher. Calls are audited the same way: a keyed 1% of the tiles whose calls are kept (25% in E7’s adversarial runs, none in its targeted cases) is called again and compared with the kept records, and a difference fails the run.

### Call reuse, calling tiles and the reach check

On real reads every arm calls with BCFtools 1.21 (mpileup piped into call) over the same content-defined tiles of about 5 kb (E7’s synthetic tiles are given with its cases), whose boundaries lie where a 32-mer’s hash is a strict local minimum, so that boundaries move with copied content. Tiles are called many per process by a build of BCFtools 1.21 (1.21-gsq-b1) that, before each tile, clears the bias values that the previous tile leaves behind and reseeds the random generator that mpileup uses at deep columns. Each tile then gets the records it gets when called alone. Every original analysis checks this on a keyed sample of 2,000 tiles and up to 1,000 tiles with a column deeper than 255 reads, called again one per process with stock BCFtools; one differing line stops the campaign.

A new tile that is the exact image of an old tile through one copied piece keeps the old tile’s records, with positions moved, unless something the caller reads changed within the tile’s pad: the span of an alignment record whose caller’s view changed (every fixed field, the name, CIGAR, sequence and qualities, and the auxiliary fields RG, NM, BQ, ZQ and CG), an old record that cannot be moved, or a changed interval of the reference (Proposition 24, which states this condition alone; Supplementary Note 3). BCFtools’ indel caller also reads the reference beyond an indel for as long as its repeat continues, with no bound but the end of the sequence. For every tile the reach check records the interval of the reference those scans can read, from the alignments and the reference, and keeps the tile’s calls only if that whole interval was copied in one piece with the tile’s shift (call/bcftools-mpileup/6).

The update calls each sequence as soon as the merge has written all its records, while the merge writes the next, and assembles the VCF file from the kept and new tiles’ records.

### The planner

The planner decides between reuse and full recomputation before any read is mapped. An update whose zones cover more than half of the genome is planned as full recomputation, and no reuse arm runs. Otherwise the planner classifies a sample of pairs, writing nothing, and estimates the share that would be re-mapped with a 95% interval: from the first 2,000,000 pairs of the input, which takes seconds but is only as representative as the file’s order (NA12878’s files were rebuilt by samtools collate, which shuffles pairs), and from a keyed subsample drawn across the whole input, read with its own original analysis’ reports. It plans reuse when the interval’s upper bound is below 0.85, and predicts a speedup from a cost model of the aligner’s fixed cost, the re-mapped pairs’ difficulty and the merge (Supplementary Note 2). E9 compares each estimate with the share the E1 arm then re-mapped.

### Data and truth sets

NA12878’s reads are the 30×, 2 × 150-base data of the 1000 Genomes high-coverage collection [23], decoded from the published CRAM file into 379,067,602 pairs (samtools collate and fastq). The old reference is GRCh38’s no-alt analysis set; the new references are GIAB’s masked releases (grc-v2 and, for E6, grc-v1) and the constructed updates above. For E3, HG002 (355,791,257 pairs) and HG005 (362,902,254) come from published 30× PCR-free NovaSeq FASTQ files [26], and HG00096 (384,024,565) and NA19240 (363,585,660) from the 1000 Genomes high-coverage CRAM files [23], decoded as NA12878’s. Coverages are nominal: 30× is the published data sets’ stated coverage, and the subsamples called 2×, 5× and 15× are keyed fractions 0.067, 0.17 and 0.5 of NA12878’s pairs, which hold 113.7 Gb of read bases, 36.7 times the 3.10 Gb of GRCh38’s analysis set. E11 aligns NA12878’s reads to T2T-CHM13v2.0 and updates them to its analysis set with chrY’s pseudoautosomal regions masked [3, 27].

Accuracy is scored against GIAB’s v4.2.1 benchmarks [25] for HG001 (NA12878), HG002 and HG005 on GRCh38 (chromosomes 1–22), in their confident regions less every changed base, for the updates that keep coordinates, and for HG002 also against GIAB’s benchmark of challenging medically relevant genes (CMRG) [2]. Three strata are reported: all of these regions; the regions where full recomputation’s alignments changed (18.3 Mb for NA12878 on grc-v2); and the partner loci, the true copies of the masked false duplications to which reads move (432,022 bases in 10 intervals for NA12878; for HG002, 600,465 bases against v4.2.1 and 100,503 bases in 13 intervals against CMRG). HG00096 and NA19240 have no GIAB benchmark and are compared with full recomputation alone.

Some records cannot be assessed by the scorer: compared with themselves, full recomputation’s calls on grc-v2 leave 25,393 records unmatched, every one overlapping another record of the same call set (the caller’s SNV and indel records at one locus). The intervals of such records, each widened by 10 bases (23,902 intervals, 672,908 bases), are left out of every method’s counts alike, and scores are reported both with and without them. Records whose REF or literal ALT holds a character outside the VCF alphabet are set aside before any tool or score reads the calls: there were none in NA12878’s calls, and one or two in each further genome’s, where GRCh38 holds an IUPAC ambiguity code on chr3. Exactness compares the files as written, these records included.

### Competing methods

Every competing method starts from the same original analysis and, where it produces alignments, ends with the same tiled calls as full recomputation. Each receives a map derived from the verified certificates. LevioSAM2, CrossMap and BCFtools/liftover receive a standard UCSC chain of the certified pieces, in which a same-length replacement such as a substitution or a mask stays inside an aligned block, a length change is a gap and a new chain starts where order breaks; adapted AirLift receives a chain of the identical copied segments, in which every changed base is a gap; region re-mapping receives the changed intervals, and its wide arms the partner loci of the masked copies as well.

- **LevioSAM2 0.5.0** [9] runs its own paired-end workflow (lift, sort, collate, re-alignment of deferred reads with the campaign’s minimap2 command, reconciliation, merge) with its Illumina preset, its alignment-score cut scaled to minimap2’s scoring, and all threads. Its chain index is per-update preparation, reported apart.
- **AirLift** (adapted) [10] is its published pipeline (commit 038a558, run_pipeline.sh) with FastRemap 1.0.0 [11], BWA 0.7.18 and seqtk 1.4, changed in four ways for this benchmark: its region steps were re-implemented from its scripts; reads are allowed errors in 4% of their length; FastRemap is given the library’s insert size; and a pair chosen by either mate is re-mapped whole with the campaign’s minimap2 command, its records replacing the lifted ones. Its results describe this configuration, not AirLift as its authors evaluated it. Its BWA index (36.6 min, made once) is reported apart. It ran on grc-v2 and rearrange.
- **CrossMap 0.7.3** [7], which is single-threaded, lifts the BAM file in 96 chunks, 32 at a time (records are lifted independently, so the chunks’ union is CrossMap’s output), with the sample’s measured insert size for its proper-pair window. On VCF files it lifts the original calls, as written and after normalisation (multi-allelic records split, indels left-aligned).
- **BCFtools/liftover** [8] (BCFtools 1.21 and its plugin) lifts the original calls, as written and normalised; its normalised output is sorted again after its last normalisation.
- **Region re-mapping**, in the manner of FixItFelix [12], re-maps every pair with an old record within 1 kb of a changed interval, with the campaign’s minimap2 command, merges with gl1-seq’s engine and calls again the tiles that meet those intervals. The wide arm adds the partner loci and widens every interval by 5 kb, for the re-mapping and for the calls; the wide arm with gl1-seq’s call planner plans its calls with that planner from its own merged alignments, so it calls again the tiles whose records changed in its own output or whose reach was not copied in one piece, and audits no tiles. The wide arms need a list of partner loci and coordinates that stay put, so they ran on grc-v2 only. FixItFelix itself also re-maps the reads of the homologous regions that an error affects; the wide arm, given the partner loci, is the closer configuration, and the narrow arm, which re-maps the changed regions alone, is a baseline rather than FixItFelix’s workflow.

### Machine, timing and fairness

The campaign ran on one machine: an AMD Ryzen 9 8945HX (16 cores, 32 hardware threads) on a Minisforum board, with 64 GB of DDR5–4800 memory in two channels (61 GB visible) and a Samsung 990 2-TB NVMe disk holding ext4 with a weekly trim. The CPU frequency driver was amd-pstate-epp in active mode, with the governor powersave, as installed, and the energy-performance preference performance; package energy was readable. The operating system, kernel, firmware and memory modules recorded by the campaign’s check stage are in Supplementary Table 6. Tools: minimap2 2.28-r1209 and its reporting builds, samtools and BCFtools 1.21 and BCFtools 1.21-gsq-b1, LevioSAM2 0.5.0, CrossMap 0.7.3, FastRemap 1.0.0, BWA 0.7.18, seqtk 1.4, RTG Tools 3.13, and the gl1-seq engine 5.8.0, whose binary’s SHA-256 is recorded with every result.

One resource rule held for every arm: all 32 threads for every program (E4 alone set every program to 6, 12, 19, 25 or 32 threads, the sort memory unchanged in total); 16 GB in all for samtools sort beside an aligner and 32 GB for a sort alone; tiles called 32 at a time; the default BAM compression level. Full recomputation is the optimised pipeline: minimap2 piped into samtools sort, the index written while sorting, and batched tile calls. Before each timed arm, outside its time, the campaign read the arm’s inputs through once when they fitted in half of the memory, waited until the CPU was below 60 °C (at most 3 min), trimmed the file systems it writes to, and wrote a 2,048-MiB test file with direct I/O, holding the arm back while the rate was below 300 MB/s (at most 900 s). Over the 137 timed arms of the update runs, the test write ran at 316 to 6,300 MB/s (median 5,605), no arm started below the floor, and the hottest disk sensor read 72 °C. The processor ran hot under load: its hottest reading was 100.25–100.5 °C in each of the three full recomputations on grc-v2 and 98.5–99.0 °C in gl1-seq’s three runs, and one of the replicate full recomputations (E2) read 1.0 GB back from swap (18 GB of swap, swappiness 10). Every step’s record holds its peak temperature, clock frequency and swap traffic; these readings do not show how much heat or swapping changed the times.

Each step of each arm was measured for wall time, CPU time per process, peak memory of the process tree (proportional set size), bytes read and written, CPU frequency, temperature and package energy. For each step with an aligner, the kernel’s counters recorded what the stage after the aligner waited for: request latencies, requests in flight, pressure stall information and the busiest thread. The original analysis is charged to no arm; what gl1-seq adds to it is measured against a control run of stock minimap2 and samtools sort on the same reads. Preparation shared by every genome on an update (plans, zones, indexes, chains, LevioSAM2’s index and AirLift’s BWA index) is reported apart from per-genome times. Because finer tiles cost an arm that calls every tile a little more, the original BAM file was also called at 250-kb tiles: 8.3 min against 9.1 min at 5-kb tiles, a difference of 48.9 s, and speedups are also given against a full arm without that cost.

Every stage’s design was fixed before campaign v62 began, and the results are reported stage by stage. The method, its rules and the campaign’s code were developed over earlier campaigns, documented in the runbook, that used grc-v2 and NA12878 among their data; v62 is the protocol frozen after them, not an independent test of rules refined on those data. A keyed 1% subsample of the reads first ran every arm as a pilot, which stops the campaign on any problem. A gl1-seq arm that is not exact stops the campaign wherever it happens, and each stage’s records are read for failed, confirmed or repeated arms.

### Experiments

Each experiment answers one question with a design fixed before the campaign began.

| **Experiment** | **Question** | **Design** |
|---|---|---|
| E1 | Speed, exactness and accuracy of every arm | NA12878 at 30×; four updates; full recomputation, gl1-seq under its rules and five competing tools in ten configurations |
| E2 | Run-to-run variation | gl1-seq on grc-v2 and rearrange, and full recomputation on grc-v2, each run twice more after E1 |
| E3 | Other genomes | HG002, HG005, HG00096 and NA19240 at 30× updated to grc-v2; on HG002 every competing method except CrossMap on BAM files |
| E4 | Threads | a keyed 2× subsample at 6, 12, 19, 25 and 32 threads, every program at that count |
| E5 | Coverage | keyed 5× and 15× subsamples, each with its own original analysis |
| E6 | Successive corrections | grc-v1, then grc-v2 from grc-v1’s gl1-seq outputs |
| E7 | Updates built to break reuse | 200 synthetic 3-Mb references and updates (467 gl1-seq runs; 100-kb tiles) and 68 targeted cases (5-kb tiles; the chained updates 100-kb), of which 65 ran (in 3 the tract fell within one tile, leaving nothing to test) |
| E8 | Pooled audits | every audit of E1, E3, E6 and E7, each trial counted once; every run’s audits in Supplementary Table 10 |
| E9 | The planner | estimates from the first two million pairs and from a keyed subsample, against E1’s measured shares |
| E10 | CRAM archives | NA12878 as CRAM 3.0 and 3.1; gl1-seq and full recomputation from CRAM to CRAM on grc-v2 |
| E11 | A second assembly | NA12878 on T2T-CHM13v2.0, updated to its analysis set with chrY’s pseudoautosomal regions masked |
| E12 | Successive moving updates | a keyed 17% subsample; rearrange, then a second rearrangement from the first step’s outputs, under each moving rule |

Synthetic reads (E7) are 2 × 150-base pairs. For each adversarial case wgsim simulates 150,000 pairs from a haplotype of the reference (insert 400 ± 60 bases, base error rate 0.2%), 3% of them with a short insert, the adapter and a poly-G tail. The targeted cases use 30,000 such pairs for the chained updates and error-free pairs tiled along the haplotype for the others: every 10 bases on the A-rich tract’s reference, and every 120 bases, with five constructed pairs among them, for the seed filter. The targeted cases are an indel at the start of a 12-kb A-rich tract interrupted every 11–20 bases, with a substitution, a mask or an insertion placed beyond the indel’s tile inside the tract, each run with and without the reach check; pairs matching a minimizer stored 6,001 times and one stored once, with updates that mask the rare one, restore it, and mask one copy of the frequent one; and chains of two updates on a repeat-rich reference, an insertion followed by a deletion and a mask followed by an insertion, under both moving rules. Calling tiles have a mean length of about 100 kb on the adversarial references and in the chained cases, and about 5 kb, as on real reads, in the A-rich tract and seed-filter cases.

### Evaluation and statistics

An arm is exact when its BAM records equal full recomputation’s one by one and in order, its index equals samtools’ index of the same file as readers use it and byte for byte, and its VCF records equal full recomputation’s line by line, with the header’s lines too, except those that record BCFtools’ commands, the file’s date and its source (##bcftools_, ##fileDate, ##source); the BAM headers’ @SQ and @RG lines are compared as well. Replicate runs are compared with full recomputation’s files where they are at hand and otherwise with its content digests (its BAM records in order and its VCF records); full recomputation’s repeated runs are compared with each other by the same digests.

For inexact arms, each read is classified by the first kind of difference that applies to its primary records: mapped in one file only; placed elsewhere; FLAG, such as the proper-pair bit the caller reads; mate fields or template length only; mapping quality only. Call records are classed as identical, same genotype with other fields differing, another genotype, missed, or extra. Lift-over output is first ordered as the comparison walks the sequences. For lift-over arms the calls are also compared as variants after both sets are normalised (multiallelic records split, indels left-aligned on the new reference); an allele counts once per record and alternative allele, only records whose genotype holds the alternative allele count as calls, and records with genotype 0/0 are counted apart.

Accuracy is scored with RTG Tools vcfeval 3.13 [32] on all records, without a score threshold, following GA4GH definitions [33], against GIAB’s benchmark and against full recomputation’s calls. Before scoring, every call set is normalised against its own reference (bcftools norm with REF checking: indels left-aligned, alleles trimmed, records whose REF is not the reference’s left out and counted), and records whose genotype names an allele they do not have are left out and counted (325 of CrossMap’s records on grc-v2). Full recomputation’s calls scored against themselves give F1 0.9948 on grc-v2 rather than 1, because of the overlapping records above. This self-comparison value is a reference, not a ceiling: a call set that leaves out such records could score higher against it. Any arm whose calls equal full recomputation’s has the same value.

E1 speedups are ratios of single runs’ wall times. E2 speedups are ratios of median wall times over three runs, with 95% percentile bootstrap intervals from 4,000 resamples of each arm’s runs [34], which with three runs per arm describe repeatability on this machine; coefficients of variation are population standard deviations over means. Failure-rate bounds are one-sided 95% Clopper-Pearson bounds [35]; with no failure in n trials, 1 − 0.05^1/*n*^. A run’s bound over all its reused pairs combines its two audit classes’ bounds, each at 97.5%, weighted by class size, so that both hold together with probability at least 95%. A class that drew fewer than 80% of the audits its rate and size imply (with at least 100 implied) gets no bound, and neither does its run over all its reused pairs; its audits are reported as the number that differed. The planner’s estimates are 95% intervals, judged by whether they cover the measured share.

### The chromosome 21 pilot and the whole reference

Two contracts, compiled with solc 0.8.28, hold the pilot. GenomeStore keeps each gl1-seq object (a leaf, a record page or a node) as the code of a data contract at the CREATE2 address salted with its identifier. It computes the identifier from the bytes, checks the framing of each leaf and page (codec tag, length field, byte count and record lengths), and stores a node only after all its children, one level below and of one family, with the lengths the node records. GenomeRegistry records assemblies, each with a list of per-sequence layers, and genomes, each a manifest of haplotype deltas against an assembly. Anyone may register a sequence identifier, since it follows from stored objects; only curators add assemblies and genomes, and an entry’s records (an assembly’s sequences, a genome’s manifest) are fixed once added. The curator who added an entry, while still a curator, or the registry’s owner can set its status to active, withdrawn or superseded, so a withdrawn entry can be made active again, and can replace an assembly’s list of layers, derived data that readers check against the sequences; each change is logged as an event.

The reference is chr21 of UCSC’s GRCh38 analysis set. Its layers hold the soft-masked runs of each leaf, the G+C and non-ACGT counts of each leaf, the genes and transcripts of GENCODE release 50 (comprehensive annotation) [36] with HGNC descriptions, and the reviewed UniProtKB/Swiss-Prot entries of its coding genes [37], each stored as a protein sequence tree. The genomes are four parent–child trios (child, father and mother, from IGSR’s pedigree file) selected from the 1000 Genomes 30× phased SNV, indel and structural-variant panel of chr21 (20220422 release) [23]. A sample’s phased genotype gives one allele per haplotype. Records whose FILTER is not PASS, symbolic and spanning alleles, missing alleles, a REF that differs from the reference, contigs the reference lacks, and an allele whose REF span starts inside an earlier applied one on the same haplotype are left out and counted, never guessed. Each haplotype’s edits are then normalized (trimmed, and indels left-aligned within repeats but never into the previous edit), and adjacent substitutions become one complex edit. In the general case normalization does not make a delta unique: in ACGT, replacing CG with GC, or deleting the C and inserting it after the G, rebuilds the same haplotype from different edits. What is canonical is the rebuilt haplotype’s identifier, which equal sequences share however their edits are written, and which each manifest record names.

The twelve genomes are open-access samples of the 1000 Genomes Project, whose data IGSR releases publicly. IGSR’s sample collection principles [38], the 1000 Genomes Project’s criteria for its collections, provide for public release without individual identifiers or medical information and for broad use, and state that data cannot be withdrawn once released. No participants were recruited for this work.

A haplotype delta is a record tree of edits sorted by position, each with its position, the number of reference bases it deletes, the coordinate shift before it and its inserted bases, written inline or, beyond 4,000 bases, as the identifier of a stored sequence. A genome’s manifest holds, for each sequence and haplotype, the reference’s length, the delta’s record count and root, the rebuilt haplotype’s length and identifier, and its edits by class. Readers recompute every identifier they read and check canonical form by rebuilding: a haplotype rebuilt from the reference and its delta gives the manifest’s identifier only if every leaf boundary and grouping of its tree is canonical. A region’s edits are found by interpolation search over the delta’s pages, alternating with bisection, so that reaching a region takes at most O(log pages) reads.

The release’s pilot script prepares every object, entry and transaction on a Python mirror of both contracts, which applies their checks in their order and is tested word for word against the compiled contracts in revm. It rebuilds every haplotype from the prepared objects to its identifier before anything is sent, sends transactions of at most 384 kB of call data, and reads the chain back against the prepared objects. A mirror tool keeps a verified local copy of everything the registry’s entries reach, and a comparison tool compares a gene’s transcripts across genomes, naming each variant in HGVS with Sequence Ontology consequence terms.

Release 5.11.19 wrote the whole reference and genomes in the same way, to the same two contracts and reusing chromosome 21’s objects. It rebuilt every reference sequence and every haplotype to its identifier before anything was sent and, after the write, read back from the chain every object’s entry in the store, whose CREATE2 address follows from the object’s bytes, the full code of 2,001 objects spread evenly over the pack, every sequence’s registration and every entry. Its entries name the pilot entries they supersede. A father carries one X, so his chrX is one haplotype: a genotype gives its allele only when all its alleles agree, and a heterozygous genotype is left out and counted, in the pseudoautosomal regions because the second copy is chrY’s and which allele the X carries is not known, elsewhere because it contradicts a single X. The four fathers had 26,484 such genotypes, all in the pseudoautosomal regions, as each genome’s metadata records.

Private and controlled-access genomes are not written to a chain. For them the release provides salted commitments. An institution describes each private object, such as a read set, an alignment, a call set or an update’s result, by a record of its digests and of how it was made, naming the sample only by the institution’s own code. Each record is committed as keccak256(“gl1seq-commit/1” ‖ salt ‖ keccak256(record)) with a fresh 32-byte salt, so that a leaf reveals nothing about its record and cannot be checked by guessing, even for a record that could take only a few values. A batch commits the head of an RFC 9162 Merkle tree over its leaves [39] in one transaction of about 147,800 gas, whatever its size. The records, salts and data stay with the institution, which can prove a record’s inclusion to any party it chooses. Without its salt a leaf cannot be tied to its record, so once every copy of a salt is destroyed nothing ties that leaf to it; this does not recall a salt or proof already given to another party, and the commitment stays on chain. The commitment registry also records withdrawal of a leaf, revocation of a batch and attestations by third parties, which change an entry’s status, not the chain’s history.

### Use of AI tools

Claude (Anthropic), an AI assistant, was used to verify the paper’s numbers and references against their sources, to help write the software and the campaign’s code, to help analyse the campaign’s results, and to help draft and edit the text. The author directed the work, checked all of it and is responsible for the content.

## Data availability

All inputs are public. The reads of NA12878, HG00096 and NA19240 are in the 1000 Genomes high-coverage collection (IGSR, 30x GRCh38), and those of HG002 and HG005 in the published PCR-free NovaSeq data set [26]. The old reference is GRCh38’s no-alt analysis set (GCA_000001405.15). GIAB’s masked releases are at giab.s3.amazonaws.com, with the interval list GCA_000001405.15_GRCh38_GRC_exclusions_T2Tv2.bed; T2T-CHM13v2.0 and its analysis set with chrY’s pseudoautosomal regions masked are from the T2T consortium’s release in the human-pangenomics bucket [27]. The v4.2.1 benchmarks for HG001, HG002 and HG005 and the CMRG benchmark for HG002 are at [GIAB’s FTP site](https://ftp-trace.ncbi.nlm.nih.gov/ReferenceSamples/giab/release/). The major-allele updates use the 1000 Genomes 30× panel’s allele frequencies. The source catalog of gl1-seq 5.11.18 (bench/home/sources.json) gives each public input’s address, or the index or directory listing and the file pattern that select it. For six of the eight updates the results archive below holds the full plan, with the SHA-256 of both references and of every certificate; for major-snv and major it holds the plan’s summary and the SHA-256 of the complete plan. The archive also records the reads’ fingerprints and digest as each arm checked them, and every tool’s version as the tool reported it or, for FastRemap, which reports none, as its package names it. The campaign’s own lock file, which pinned every download by its SHA-256, the record of the tools’ source builds and the competing tools’ package environments are not in these archives. The campaign’s results archive, gl1seq-v62-campaign-data.tar.gz (SHA-256 `dc43c919dfada3ddff9644f799ccddd48b4105c037c37117772a1c5c6edd1ecd`), is attached to the same release 5.11.18 of github.com/bioinformatics-company/gl1-seq as the software (Code availability). It holds the campaign’s measurements, step records, commands and reports, and the table exports, figures, plotting scripts and audit scripts as frozen with campaign v62, and no reads, alignments or variant calls. Some figure labels, some table wording and the displayed precision of F1 were revised for this paper after the archive was frozen; no measurement changed. It includes the campaign’s audit key, with which anyone can draw again, from the public reads, the keyed subsamples of the pilot, E4, E5 and E12 and every run’s audited pairs. The archive’s files are also in the repository github.com/bioinformatics-company/gl1-seq-paper, file for file, with the archive attached to its release campaign-v62; a check there recomputes the paper’s checked numbers, Supplementary Table 10 and the ledger’s manifests from the records on every change.

The chromosome 21 pilot is readable from GenesisL1 (chain id 29): store contract 0x955ee39cca0e281cb74b672ade7dbc3ced1e5374, registry 0x7380e7787566eb1a2f069aeefb9664abbebae020. Its inputs are chromosome 21 of UCSC’s GRCh38 analysis set, GENCODE release 50, the reviewed human entries of UniProtKB/Swiss-Prot and the 1000 Genomes 30× phased panel of chromosome 21 (20220422 release), each named with its release or checksum in the metadata that the registry records. The same registry holds the whole reference and the 12 genomes over chromosomes 1 to 22 and X, written on 26 and 27 November 2026 by release 5.11.19 from GRCh38’s no-alt analysis set without chrEBV, GENCODE release 50, HGNC’s gene names, UniProtKB/Swiss-Prot, the same panel’s chromosomes 1 to 22 and X and IGSR’s pedigree file. Its assembly, annotation-layer and genome records give the SHA-256 of the reference FASTA and of the GENCODE, HGNC, UniProt and panel VCF inputs, and the genome records give the sex, population and family taken from the pedigree file, whose checksum, like the deployment’s transaction and read-back logs, is not in these archives. DEPLOYMENTS.md in github.com/bioinformatics-company/gl1-seq lists every entry and the contracts with their sources, compiler settings and metadata hashes, and the repository’s genome/check_contracts.py checks the code on chain against the build. The atlas at app.gl1-seq.com serves the entries from a mirror that checks every object against its identifier.

## Code availability

gl1-seq 5.11.18 with engine 5.8.0, released into the public domain (Unlicense), is the release this paper reports. Its archive, gl1-seq-5.11.18.tar.gz (SHA-256 `fcaab585abfd0f9e8b376b3d761058ba4629f4ee356d32e06ae3301b6ff04d73`), is attached to release 5.11.18 of the gl1-seq repository, github.com/bioinformatics-company/gl1-seq/releases. It holds the library and command line, the engine, the ports to Go, C++ and JavaScript, the contracts, the campaign (bench/v4) with its runbook, commands and parameters, the reporting builds of minimap2 and the batch build of BCFtools as patches, and the script that draws the campaign report’s figures. Supplementary Notes 1 and 2 are files of the archive, linked here at the tag v5.11.18: Note 1, on sequence identity and splice certificates, is THEORY.md, sections 1 to 13 (https://github.com/bioinformatics-company/gl1-seq/blob/v5.11.18/THEORY.md), with the specification SPEC.md (https://github.com/bioinformatics-company/gl1-seq/blob/v5.11.18/SPEC.md); Note 2, on certified reuse, is THEORY.md, section 14, with the engine’s design notes, engine/DESIGN.md (https://github.com/bioinformatics-company/gl1-seq/blob/v5.11.18/engine/DESIGN.md). Supplementary Note 3, in the Supplementary Information, states the rules this paper reports as the release holds them and marks the propositions of Note 2 that they correct or supersede. The archive, not the repository’s main branch, is the version this paper reports; the repository’s tag v5.11.18 holds its files, file for file. Later releases leave campaign v62 as it ran. Release 5.11.19 adds the whole-genome tools that wrote the reference to the ledger. Release 5.11.20 licenses gl1-seq as an open standard, its code under the Apache License 2.0, its specification (SPEC.md and THEORY.md) under CC BY 4.0 and its conformance vectors under CC0 1.0, with a royalty-free patent pledge, and 5.11.21 adds the deployment records and continuous integration; neither changes an identifier, object, proof or result. Releases up to 5.11.19 stay in the public domain. The atlas behind app.gl1-seq.com is at github.com/bioinformatics-company/gl1-seq-atlas, under the Apache License 2.0. Rerunning the campaign needs the archive and the public inputs listed under Data availability. Its runbook downloads and builds the tools again, so a new run can get other versions than v62’s; the campaign’s records name the versions v62 used. The results archive holds the campaign’s outputs and its plotting and audit scripts as frozen with v62, not its software.

## Acknowledgements

The reads, references and benchmarks come from the 1000 Genomes Project, the Genome in a Bottle Consortium, the Telomere-to-Telomere Consortium and the authors of the public PCR-free NovaSeq data set; the genes and proteins on the ledger come from GENCODE, HGNC and UniProt. The 1000 Genomes high-coverage data were generated at the New York Genome Center with funds provided by NHGRI grants 3UM1HG008901-03S1 and 3UM1HG008901-04S1, from cell lines obtained from the NHGRI Sample Repository for Human Genetic Research and the NIGMS Human Genetic Cell Repository at the Coriell Institute for Medical Research [23].

## Author contributions

M.F. conceived and designed gl1-seq and the benchmark campaign, wrote the software, ran the campaign, analysed the results and wrote the paper, with the AI assistance described in Methods.

## References

[1] Schneider, V. A. et al. Evaluation of GRCh38 and de novo haploid genome assemblies demonstrates the enduring quality of the reference assembly. Genome Res. 27, 849–864 (2017). 10.1101/gr.213611.116

[2] Wagner, J. et al. Curated variation benchmarks for challenging medically relevant autosomal genes. Nat. Biotechnol. 40, 672–680 (2022). 10.1038/s41587-021-01158-1

[3] Nurk, S. et al. The complete sequence of a human genome. Science 376, 44–53 (2022). 10.1126/science.abj6987

[4] Aganezov, S. et al. A complete reference genome improves analysis of human genetic variation. Science 376, eabl3533 (2022). 10.1126/science.abl3533

[5] Ballouz, S., Dobin, A. & Gillis, J. A. Is it time to change the reference genome? Genome Biol. 20, 159 (2019). 10.1186/s13059-019-1774-4

[6] Hinrichs, A. S. et al. The UCSC Genome Browser Database: update 2006. Nucleic Acids Res. 34, D590–D598 (2006). 10.1093/nar/gkj144

[7] Zhao, H. et al. CrossMap: a versatile tool for coordinate conversion between genome assemblies. Bioinformatics 30, 1006–1007 (2014). 10.1093/bioinformatics/btt730

[8] Genovese, G. et al. BCFtools/liftover: an accurate and comprehensive tool to convert genetic variants across genome assemblies. Bioinformatics 40, btae038 (2024). 10.1093/bioinformatics/btae038

[9] Chen, N.-C. et al. Improved sequence mapping using a complete reference genome and lift-over. Nat. Methods 21, 41–49 (2024). 10.1038/s41592-023-02069-6

[10] Kim, J. S. et al. AirLift: a fast and comprehensive technique for remapping alignments between reference genomes. IEEE Trans. Comput. Biol. Bioinform. 23, 589–597 (2026). 10.1109/TCBB.2024.3433378

[11] Kim, J. S. et al. FastRemap: a tool for quickly remapping reads between genome assemblies. Bioinformatics 38, 4633–4635 (2022). 10.1093/bioinformatics/btac554

[12] Behera, S. et al. FixItFelix: improving genomic analysis by fixing reference errors. Genome Biol. 24, 31 (2023). 10.1186/s13059-023-02863-7

[13] Di Tommaso, P. et al. Nextflow enables reproducible computational workflows. Nat. Biotechnol. 35, 316–319 (2017). 10.1038/nbt.3820

[14] Mölder, F. et al. Sustainable data analysis with Snakemake. F1000Research 10, 33 (2021). 10.12688/f1000research.29032.2

[15] Yates, A. D. et al. Refget: standardized access to reference sequences. Bioinformatics 38, 299–300 (2022). 10.1093/bioinformatics/btab524

[16] Pedersen, E., Willassen, N. P. & Bongo, L. A. Transparent incremental updates for genomics data analysis pipelines. In Euro-Par 2013: *Parallel Processing Workshops*, Lecture Notes in Computer Science 8374, 311–320 (Springer, 2014). 10.1007/978-3-642-54420-0_31

[17] Terranova, J. & Zhang, J. Pin and replay, or refuse: conditional exactness and probabilistic validation across reference releases. Preprint at *arXiv* https://arxiv.org/abs/2611.02182 (2026).

[18] Merkle, R. C. A digital signature based on a conventional encryption function. In *Advances in Cryptology — CRYPTO ’87*, Lecture Notes in Computer Science 293, 369–378 (Springer, 1988). 10.1007/3-540-48184-2_32

[19] Xia, W. et al. FastCDC: a fast and efficient content-defined chunking approach for data deduplication. In Proc. 2016 *USENIX Annual Technical Conference* 101–114 (USENIX Association, 2016). https://www.usenix.org/conference/atc16/technical-sessions/presentation/xia

[20] Wang, S. et al. ForkBase: an efficient storage engine for blockchain and forkable applications. Proc. VLDB Endow. 11, 1137–1150 (2018). 10.14778/3231751.3231762

[21] Li, H. Minimap2: pairwise alignment for nucleotide sequences. Bioinformatics 34, 3094–3100 (2018). 10.1093/bioinformatics/bty191

[22] Danecek, P. et al. Twelve years of SAMtools and BCFtools. GigaScience 10, giab008 (2021). 10.1093/gigascience/giab008

[23] Byrska-Bishop, M. et al. High-coverage whole-genome sequencing of the expanded 1000 Genomes Project cohort including 602 trios. Cell 185, 3426–3440.e19 (2022). 10.1016/j.cell.2022.08.004

[24] Dewey, F. E. et al. Phased whole-genome genetic risk in a family quartet using a major allele reference sequence. PLoS Genet. 7, e1002280 (2011). 10.1371/journal.pgen.1002280

[25] Wagner, J. et al. Benchmarking challenging small variants with linked and long reads. Cell Genom. 2, 100128 (2022). 10.1016/j.xgen.2022.100128

[26] Baid, G. et al. An extensive sequence dataset of gold-standard samples for benchmarking and development. Preprint at *bioRxiv* 10.1101/2020.12.11.422022 (2020).

[27] Rhie, A. et al. The complete sequence of a human Y chromosome. Nature 621, 344–354 (2023). 10.1038/s41586-023-06457-y

[28] Hsi-Yang Fritz, M., Leinonen, R., Cochrane, G. & Birney, E. Efficient storage of high throughput DNA sequencing data using reference-based compression. Genome Res. 21, 734–740 (2011). 10.1101/gr.114819.110

[29] Bonfield, J. K. CRAM 3.1: advances in the CRAM file format. Bioinformatics 38, 1497–1503 (2022). 10.1093/bioinformatics/btac010

[30] Wood, G. Ethereum: a secure decentralised generalised transaction ledger. Ethereum Project Yellow Paper https://github.com/ethereum/yellowpaper (2014).

[31] Campbell, D. R. Jr, et al. Taming the reference genome jungle: the refget sequence collection standard. Bioinformatics 42, btag554 (2026). 10.1093/bioinformatics/btag554

[32] Cleary, J. G. et al. Comparing variant call files for performance benchmarking of next-generation sequencing variant calling pipelines. Preprint at bioRxiv 10.1101/023754 (2015).

[33] Krusche, P. et al. Best practices for benchmarking germline small-variant calls in human genomes. Nat. Biotechnol. 37, 555–560 (2019). 10.1038/s41587-019-0054-x

[34] Efron, B. Bootstrap methods: another look at the jackknife. Ann. Stat. 7, 1–26 (1979). 10.1214/aos/1176344552

[35] Clopper, C. J. & Pearson, E. S. The use of confidence or fiducial limits illustrated in the case of the binomial. Biometrika 26, 404–413 (1934). 10.2307/2331986

[36] Mudge, J. M., et al. GENCODE 2025: reference gene annotation for human and mouse. Nucleic Acids Res. 53, D966–D975 (2025). 10.1093/nar/gkae1078

[37] The UniProt Consortium. UniProt: the Universal Protein Knowledgebase in 2025. Nucleic Acids Res. 53, D609–D617 (2025). 10.1093/nar/gkae1010

[38] International Genome Sample Resource. Sample collection principles. IGSR https://www.internationalgenome.org/sample_collection_principles/ (2015).

[39] Laurie, B., Messeri, E. & Stradling, R. Certificate Transparency Version 2.0. RFC 9162 (IETF, 2021). 10.17487/RFC9162

