## Supplementary Information: Supplementary Note 3 and Supplementary Tables 1-11 for "Verifiable versioning of biological sequences enables exact incremental reanalysis"

This supplement to “Verifiable versioning of biological sequences enables exact incremental reanalysis” (Mikhail Fedorov) holds Supplementary Note 3 and Supplementary Tables 1–11. Supplementary Notes 1 and 2 are files of gl1-seq 5.11.18 (Code availability), at https://github.com/bioinformatics-company/gl1-seq/tree/v5.11.18: Note 1 is THEORY.md, sections 1 to 13, with SPEC.md; Note 2 is THEORY.md, section 14, with engine/DESIGN.md.

#### Supplementary Note 3: the rules this paper reports

The reuse rules below are those of gl1-seq 5.11.18 (engine 5.8.0), the release this paper reports, stated as that release holds them. Each is a declared semantics: its conditions are derived from the source of minimap2 2.28 or BCFtools 1.21, tested against full recomputation in every benchmark run and audited in every production run, not proven for every input. Their full statements and arguments are in the release’s engine/DESIGN.md, in the sections named. Two statements of Supplementary Note 2, in THEORY.md section 14.11, are corrected or superseded here; the release keeps both files as they were when the campaign ran.

| Rule | Statement and argument | Used in this paper |
| --- | --- | --- |
| align/minimap2-sr/7 (local) | DESIGN.md §2.8, conditions 1 and 3 and the footprint case; §2.9, the replay; §2.2, the exemption of frequent hashes | the default rule: every gl1-seq arm on real reads that names no other rule |
| align/minimap2-sr/3 (block) | DESIGN.md §2.1–2.2; THEORY.md Proposition 23, its argument corrected below | grc-v2 (pilot, E1); E7 |
| align/minimap2-sr/4 (vanish) | DESIGN.md §2.5; THEORY.md Proposition 25 | grc-v2 (pilot, E1); E7 |
| align/minimap2-sr/8 | DESIGN.md §2.10 | grc-v2 (pilot, E1) |
| Stationary and tie-free moving rules | DESIGN.md §2.2, item 4; THEORY.md Propositions 22 and 21 | rearrange (pilot, E1, E2), E12 and E7’s updates that move coordinates |
| call/bcftools-mpileup/6 | DESIGN.md §3, §3.1 and §3.2; THEORY.md Propositions 24 and 26, with the reach condition below | every arm on real reads; without the reach check only in the two ablation arms and E7’s targeted controls |

**Alignment (align/minimap2-sr/7).** A read pair’s candidate minimizers are the k-mers minimal in some window of minimap2’s sketch, a superset of those it emits; hashes stored more than 5,000 times by both indexes are left aside. A pair none of whose candidates is stored in a zone of either index keeps its old records, moved through its copied piece. A pair with such a candidate keeps them only if three conditions hold, and is otherwise re-mapped, with the failing condition recorded as its reason. Standing: every candidate whose occurrence list changed keeps its count on the same side of every seed filter’s threshold. Cluster: in each index, no anchor within its alignment reach of a change has another anchor of its strand on its sequence within chaining distance (500 bases for two 150-base reads), unless the original mapping’s report shows that no kept chain met an old zone and no tie arose, under the further conditions of DESIGN.md §2.8 (the footprint case). Duplicate: where an occurrence list changes, a replay of minimap2’s seed path for both indexes (sketch, seed filters, repetitive length and seed heap) gives the same kept seeds and filtered bases, places no removed or added anchor within chaining distance of another, and emits the other anchors in the same order, except groups at one position with no other anchor of their strand within that distance, under the conditions of DESIGN.md §2.9. Under a certificate that moves coordinates, the stationary or the tie-free rule then decides each kept pair with a candidate in a moved piece.

**The exemption of frequent hashes, corrected (Proposition 23).** Proposition 23’s argument says that a hash stored more than 5,000 times by both indexes is filtered in both seeding passes of both runs. One case contradicts it: minimap2’s mm_seed_select returns before it filters anything when a read has no more than one matching seed, so a read whose only matching seed is such a hash keeps that seed in the first pass. The exemption still holds, because a pair the rule reuses has the same number of matching seeds in both runs, so the early return is taken in both runs or in neither. When it is taken, the seed’s occurrences cannot change the pair’s records: all its anchors share one query position, minimap2 2.28 chains only anchors that advance along the query, and the short-read preset requires two anchors and a chain score of 25 where one anchor scores 21, so the first pass builds no chain from them in either run, and the re-chaining pass, when it runs, filters the hash in both runs. DESIGN.md §2.2, item 2, gives the corrected argument, as gl1-seq has since release 5.11 (releases up to 5.10 said filtered). E7’s seed-filter cases test it with a minimizer stored 6,001 times beside one stored once: masking or restoring the single copy re-maps the pairs, and masking one of the 6,001 copies reuses them, with records equal to full recomputation’s.

**Calls (call/bcftools-mpileup/6).** Tiles of about 5 kb are called many per process by BCFtools 1.21-gsq-b1, which before each tile clears the bias values the previous tile leaves and reseeds mpileup’s random generator, so that each tile gets the records it gets alone (Proposition 26). A new tile that is the exact image of an old tile through one piece copied once keeps the old tile’s records, positions moved, if two conditions hold, and is called again otherwise. The pad condition (Proposition 24): no alignment record whose caller’s view changed, no old record that cannot be moved and no changed interval of the reference lies within the tile’s pad. The reach condition: the interval of the reference that BCFtools’ indel caller can scan for the tile’s indels was copied in one piece with the tile’s shift. Two scans in BCFtools 1.21 have no bound but the end of the sequence, est_indelreg’s walk along an indel’s repeat and bcf_cgp_l_run’s homopolymer run. gl1seq reach computes, from the alignments and the reference, an interval that holds every base those scans can read for any indel the caller can consider in the tile, takes a scan that runs more than 100,000 bases past the tile to the end of the sequence, and treats the sequence’s ends as DESIGN.md §3.2 states.

**The pad condition alone, superseded (Proposition 24).** Proposition 24 states rule call/bcftools-mpileup/4, the pad condition alone, which assumes that the caller reads no reference base farther than the pad from a tile. The two scans above contradict that assumption: a change beyond the pad can alter a kept tile’s records. E7’s targeted cases show it. With an indel at the start of a 12-kb imperfect A-rich tract and an update 3.9–6.7 kb beyond the indel’s tile, the calls differed from full recomputation’s in 15 of 21 cases without the reach check and in none with it. Every arm of this paper calls under /6, except the controls run without the reach check.

**Later rules.** THEORY.md section 14.11 refers the later alignment rules to the engine’s design notes; for this paper the statements of align/minimap2-sr/5 to /8 are DESIGN.md §2.7–2.10 and this note.

### Supplementary tables

**Supplementary Table 1 | Replicates (E2; NA12878 30×).** Each arm’s runs are E1’s and two more. Speedup: ratio of median wall times, with a 95% percentile bootstrap interval (4,000 resamples); rearrange’s full recomputation ran once (1.93 h). CV: coefficient of variation of wall time. Against a full arm calling 250-kb tiles the speedups are 7.46×, 1.09× and 1.15×.

| Update | Arm | Runs | Median wall | Range | CV | Speedup (95% interval) | Every run |
|---|---|---:|---:|---:|---:|---:|---|
| grc-v2 | Full recomputation | 3 | 1.96 h | 1.90–1.96 h | 1.5% | – | identical by digest (BAM records in order, VCF records) |
| grc-v2 | gl1-seq (local, /7) | 3 | 15.7 min | 14.0–15.7 min | 5.3% | 7.51× (7.28–8.43) | exact |
| rearrange | gl1-seq (stationary) | 3 | 105.5 min | 105.2–106.0 min | 0.3% | 1.10× (1.09–1.10) | exact, by digest |
| rearrange | gl1-seq (tie-free) | 3 | 100.3 min | 100.1–100.5 min | 0.1% | 1.16× (1.15–1.16) | exact, by digest |

**Supplementary Table 2 | Threads, coverage and successive updates (E4, E5, E6, E12); NA12878.** E4: one keyed 2× subsample (25,394,691 pairs) and its original analysis, every program at the thread count shown, the sort memory unchanged in total. E5: keyed 5× and 15× subsamples (64,444,522 and 189,537,298 pairs), each with its own original analysis; 30× is E1’s run. E6: grc-v1 from the original analysis, then grc-v1 to grc-v2 from grc-v1’s gl1-seq outputs. E12: the 5× subsample, rearrange, then a second rearrangement from the first step’s gl1-seq outputs under the same moving rule; the second step’s full recomputation ran once and serves both rules. Exact: BAM records in order and VCF records equal full recomputation’s, and the index equals samtools’ index of the same file.

| Experiment | Reads | Threads | Full recomputation | gl1-seq | Speedup | Re-mapped | Exact |
|---|---:|---:|---:|---:|---:|---:|---|
| E4 | 2× | 6 | 25.3 min | 2.4 min | 10.40× | 1.32% | yes |
| E4 | 2× | 12 | 14.0 min | 1.7 min | 8.19× | 1.32% | yes |
| E4 | 2× | 19 | 11.2 min | 1.5 min | 7.29× | 1.32% | yes |
| E4 | 2× | 25 | 10.7 min | 1.4 min | 7.39× | 1.32% | yes |
| E4 | 2× | 32 | 10.3 min | 1.4 min | 7.57× | 1.32% | yes |
| E5 | 5× | 32 | 22.2 min | 3.1 min | 7.04× | 1.32% | yes |
| E5 | 15× | 32 | 59.7 min | 8.4 min | 7.10× | 1.32% | yes |
| E5 (E1) | 30× | 32 | 1.90 h | 14.0 min | 8.17× | 1.32% | yes |
| E6, grc-v1 | 30× | 32 | 1.96 h | 12.2 min | 9.63× | 0.43% | yes |
| E6, grc-v1 to grc-v2 | 30× | 32 | 1.97 h | 13.1 min | 9.05× | 1.10% | yes |
| E12, rearrange, stationary | 5× | 32 | 22.1 min | 17.6 min | 1.26× | 53.34% | yes |
| E12, rearrange, tie-free | 5× | 32 | 22.1 min | 17.0 min | 1.30× | 29.46% | yes |
| E12, second rearrangement, stationary | 5× | 32 | 22.2 min | 17.7 min | 1.25× | 53.23% | yes |
| E12, second rearrangement, tie-free | 5× | 32 | 22.2 min | 16.8 min | 1.32× | 29.52% | yes |

**Supplementary Table 3 | What gl1-seq adds to the original analysis (NA12878).**

| Map and sort (reporting build, reports kept) | Sidecar | Control map and sort | Added wall time | Added CPU time | BAM equal to the control’s | Reads digest |
|---:|---:|---:|---:|---:|---|---:|
| 1.83 h | 2.6 min | 1.76 h | 6.4% | 2.6% | yes (761,718,504 records) | 93.7 s |

Reach file of the original calls: 77.1 s; with it and the reads digest, the original analysis took 9.6 min (9.1%) longer than the control’s map and sort. Side files per genome: footprints 8.80 GB, ordinal sidecar 3.05 GB, read names 1.52 GB, tie reports 0.76 GB; 14.12 GB in all, 40.2% of the 35.12-GB BAM file. Tile plan 14 MB per reference. Tiling control: 583,285 tiles of 5 kb called in 9.1 min, 11,848 tiles of 250 kb in 8.3 min.

**Supplementary Table 4 | Updates, certificates and per-update preparation.**

| Update | Kind | Keeps coordinates | Sequences changed | Certificate bytes | Built | Verified | Zones (of genome) | Plan export | Zone preparation |
|---|---|---|---:|---:|---:|---:|---:|---:|---:|
| grc-v2 | documented | yes | 7 | 445,937 | 55.5 s | 0.1 s | 0.04% | 38.0 s | 44.7 s |
| rearrange | constructed | no | 1 | 26,994 | 21.0 s | 0.0 s | <0.01% | 37.9 s | 33.7 s |
| major-snv | constructed | yes | 23 | 654,934,019 | 13.6 min | 3.0 min | 67.5% | 47.1 min | 1.2 min |
| major | constructed | no | 23 | 691,539,461 | 14.5 min | 3.3 min | 71.4% | 49.4 min | 1.9 min |
| grc-v1 (E6) | documented | yes | 2 | 273,377 | 4.8 s | 0.1 s | 0.03% | 39.5 s | 22.7 s |
| grc-v1+grc-v2 (E6) | documented | yes | 7 | 187,504 | 50.6 s | 0.1 s | 0.02% | 39.0 s | 24.0 s |
| rearrange+rearrange2 (E12) | constructed | no | 1 | 22,645 | 25.4 s | 0.0 s | <0.01% | 38.8 s | 30.0 s |
| chm13-maskedY (E11) | documented | yes | 1 | 717,450 | 7.1 s | 0.3 s | 0.09% | 42.2 s | 30.9 s |

**Supplementary Table 5 | Time per step of every arm.** In the results archive: for full recomputation and gl1-seq, the campaign’s report, V4_RESULTS.md, section “Time per step (E1)” (https://github.com/bioinformatics-company/gl1-seq-paper/blob/campaign-v62/gl1seq-v62-campaign-data/campaign/results/V4_RESULTS.md); for every arm, the steps in each update’s record, update_NA12878_grc-v2.json, update_NA12878_rearrange.json, update_NA12878_major-snv.json and update_NA12878_major.json (https://github.com/bioinformatics-company/gl1-seq-paper/tree/campaign-v62/gl1seq-v62-campaign-data/campaign/results).

**Supplementary Table 6 | Machine and tools.** From the campaign’s check stage, in the results archive: check.json (https://github.com/bioinformatics-company/gl1-seq-paper/blob/campaign-v62/gl1seq-v62-campaign-data/campaign/results/check.json) and hardware.json (https://github.com/bioinformatics-company/gl1-seq-paper/blob/campaign-v62/gl1seq-v62-campaign-data/campaign/hardware.json): board, firmware, operating system and kernel, CPU frequency driver, governor and boost, memory modules, disk; tool versions as listed in Methods.

**Supplementary Table 7 | Partner loci of grc-v2, interval by interval (NA12878).** Benchmark variants found / missed, false calls. Genes: GENCODE v46 protein-coding.

| Interval | Genes | Benchmark variants | Old reference | Full = gl1-seq | LevioSAM2, AirLift (adapted), wide region re-mapping | Lift-overs, CrossMap BAM, narrow region re-mapping |
|---|---|---:|---:|---:|---:|---:|
| chr11:1,944,211–2,040,431 | MRPL23 | 7 | 3/4, 0 | 7/0, 1 | 7/0, 1 (AirLift 0) | 3/4, 0 |
| chr13:111,669,317-111,702,224 | – | 14 | 0/14, 0 | 14/0, 0 | 14/0, 0 | 0/14, 0 |
| chr16:19,787,197-19,802,189 | IQCK | 19 | 2/17, 1 | 19/0, 0 | 19/0, 0 | 2/17, 1 |
| chr21:13,654,084-13,799,318 | – | 14 | 1/13, 0 | 14/0, 3 | 14/0, 3 (AirLift 1) | 1/13, 0 |
| chr21:34,382,941-34,492,415 | SMIM11, C21orf140, SMIM34, KCNE1 | 1 | 0/1, 0 | 1/0, 0 | 1/0, 0 | 0/1, 0 |
| chr21:43,043,889-43,173,753 | CBS, U2AF1, CRYAA | 1 | 1/0, 0 | 1/0, 0 | 1/0, 0 | 1/0, 0 |
| chr21:43,376,746-43,571,434 | SIK1, HSF2BP, H2BC12L | 12 | 0/12, 0 | 12/0, 0 | 12/0, 0 | 0/12, 0 |
| chr21:44,113,421-44,252,890 | PWP2, GATD3, ICOSLG, DNMT3L | 32 | 7/25, 0 | 32/0, 0 | 32/0, 0 | 7/25, 0 (CrossMap VCF 6/26) |
| chr22:18,913,847-18,941,830 | DGCR6, ENSG00000283809, PRODH | 24 | 10/14, 0 | 21/3, 0 | 21/3, 0 | 10/14, 0 |
| chr8:30,394,226–30,407,219 | RBPMS | 7 | 0/7, 0 | 7/0, 0 | 7/0, 0 | 0/7, 0 |
| all | | 131 | 24/107, 1 | 128/3, 4 | 128/3, 4 (AirLift 1) | 24/107, 1 (CrossMap VCF 23/108) |

**Supplementary Table 8 | Which re-mapped pairs changed (grc-v2, gl1-seq local rule).**

| Reason re-mapped | Pairs re-mapped | Changed in any byte | Changed for the caller |
|---|---:|---:|---:|
| cluster | 3,444,047 | 178,267 (5.18%) | 170,362 (4.95%) |
| duplicate | 1,423,629 | 44,259 (3.11%) | 26,573 (1.87%) |
| standing | 139,461 | 50,476 (36.19%) | 27,549 (19.75%) |
| reused, audited | 111,479 | 0 | 0 |

**Supplementary Table 9 | Partner loci of grc-v2 in medically relevant genes (HG002, CMRG benchmark).** Benchmark variants found/missed and false calls in CMRG’s confident regions within the partner loci (100,503 bases in 13 intervals) [2]. Genes: GENCODE v46 protein-coding genes of each interval.

| Interval | Genes | CMRG variants | Old reference | Full = gl1-seq | LevioSAM2, wide region re-mapping | AirLift (adapted) | Lift-overs, narrow region re-mapping |
| --- | --- | ---: | ---: | ---: | ---: | ---: | ---: |
| chr11:1,944,211–2,040,431 | MRPL23 | 1 | 0/1, 0 | 1/0, 0 | 1/0, 0 | 1/0, 0 | 0/1, 0 |
| chr21:34,382,941-34,492,415 | SMIM11, C21orf140, SMIM34, KCNE1 | 90 | 19/71, 1 | 88/2, 2 | 88/2, 2 | 89/1, 2 | 19/71, 1 |
| chr21:43,043,889-43,173,753 | CBS, U2AF1, CRYAA | 61 | 1/60, 10 | 59/2, 3 | 59/2, 3 | 58/3, 2 | 1/60, 10 |
| chr21:44,113,421-44,252,890 | PWP2, GATD3, ICOSLG, DNMT3L | 10 | 2/8, 1 | 10/0, 0 | 10/0, 0 | 10/0, 0 | 2/8, 1 |
| all | | 162 | 22/140, 12 | 158/4, 5 | 158/4, 5 | 158/4, 4 | 22/140, 12 |

**Supplementary Table 10 | Audits by run.** Every gl1-seq run on real reads. Class 1: reused pairs with no listed minimizer, audited at $10^{-4}$; class 2: reused pairs in which a listed minimizer occurs, audited at $10^{-3}$. A subsample is drawn with the audit’s keyed hash, so it audits the pairs its full run audits, at the two rates divided by its fraction. Bounds: one-sided 95% Clopper–Pearson bounds on the rate of wrong reuse among the run’s own reused pairs of the class, from no difference in n audits ($1 - 0.05^{1/n}$); all reused combines the two classes’ 97.5% bounds, weighted by class size, and is not given where a non-empty class went unaudited or audited short ([a]). No audited pair differed in any run. In E8: counted, one of the 13 runs that E8 counts as distinct trials; repeats a counted run, the same audited pairs under the same update; distinct, not counted, a distinct trial outside E8’s design. The 467 adversarial runs of E7 (2,801,507 audits at 5% and 25%, none differing) are not listed. [a] Audited short: a class drew fewer than 80% of the audits its rate and size imply. E6’s second step audited 19,555 pairs of class 2, against about 50,800; the tie-free rule on E12’s second step audited 17,610 of class 1, against about 26,600, the same first-class audits as the stationary rule’s (and 1,177 of class 2, against about 1,400). None of a short class’s audited pairs differed (0 of 19,555 and 0 of 17,610); no bound is given for that class, or for all the run’s reused pairs, until the population its audit sampled is established. [b] Class 2 includes the pairs with a listed minimizer that the tie-free rule moved (1,410,773 at 30×), which the campaign report counts in class 1; the audit sampled them at class 2’s rate.

| Run | Experiment | Rule | Class 1 reused | Class 1 audited | Class 1 bound | Class 2 reused | Class 2 audited | Class 2 bound | All reused, bound | In E8 |
|---|---|---|---|---|---|---|---|---|---|---|
| NA12878, grc-v2 | E1 | local (/7) | 291,494,266 | 28,957 | $1.0 \times 10^{-4}$ | 82,566,199 | 82,522 | $3.6 \times 10^{-5}$ | $1.1 \times 10^{-4}$ | counted |
| NA12878, grc-v2 | E1 | block (/3) | 291,494,266 | 28,957 | $1.0 \times 10^{-4}$ | 0 | 0 | – | $1.3 \times 10^{-4}$ | counted |
| NA12878, grc-v2 | E1 | vanish (/4) | 291,494,266 | 28,957 | $1.0 \times 10^{-4}$ | 79,412,897 | 79,385 | $3.8 \times 10^{-5}$ | $1.1 \times 10^{-4}$ | counted |
| NA12878, grc-v2 | E1 | /8 | 291,494,266 | 28,957 | $1.0 \times 10^{-4}$ | 86,956,986 | 86,969 | $3.4 \times 10^{-5}$ | $1.1 \times 10^{-4}$ | counted |
| NA12878, grc-v2 | E1 | local, no reach check | 291,494,266 | 28,957 | $1.0 \times 10^{-4}$ | 82,566,199 | 82,522 | $3.6 \times 10^{-5}$ | $1.1 \times 10^{-4}$ | counted |
| NA12878, rearrange | E1 | stationary | 176,888,960 | 17,577 | $1.7 \times 10^{-4}$ | 3,178 | 4 | $5.3 \times 10^{-1}$ | $2.2 \times 10^{-4}$ | counted |
| NA12878, rearrange | E1 | tie-free[b] | 265,992,406 | 26,385 | $1.1 \times 10^{-4}$ | 1,413,951 | 1,424 | $2.1 \times 10^{-3}$ | $1.5 \times 10^{-4}$ | counted |
| HG00096, grc-v2 | E3 | local (/7) | 295,112,966 | 29,357 | $1.0 \times 10^{-4}$ | 83,655,943 | 83,828 | $3.6 \times 10^{-5}$ | $1.1 \times 10^{-4}$ | counted |
| HG002, grc-v2 | E3 | local (/7) | 276,809,469 | 27,755 | $1.1 \times 10^{-4}$ | 70,021,787 | 70,275 | $4.3 \times 10^{-5}$ | $1.2 \times 10^{-4}$ | counted |
| HG005, grc-v2 | E3 | local (/7) | 283,015,099 | 28,297 | $1.1 \times 10^{-4}$ | 70,932,184 | 71,850 | $4.2 \times 10^{-5}$ | $1.1 \times 10^{-4}$ | counted |
| NA19240, grc-v2 | E3 | local (/7) | 277,939,325 | 27,780 | $1.1 \times 10^{-4}$ | 80,728,604 | 80,879 | $3.7 \times 10^{-5}$ | $1.1 \times 10^{-4}$ | counted |
| NA12878, grc-v1 | E6 | local (/7) | 305,504,952 | 30,401 | $9.9 \times 10^{-5}$ | 71,942,302 | 71,893 | $4.2 \times 10^{-5}$ | $1.1 \times 10^{-4}$ | counted |
| NA12878, grc-v1 to grc-v2[a] | E6 | local (/7) | 324,100,752 | 32,165 | $9.3 \times 10^{-5}$ | 50,785,843 | 19,555 | – | – | counted |
| NA12878, T2T-CHM13, chrY PARs masked | E11 | local (/7) | 270,518,483 | 26,909 | $1.1 \times 10^{-4}$ | 103,310,139 | 103,264 | $2.9 \times 10^{-5}$ | $1.1 \times 10^{-4}$ | distinct, not counted |
| NA12878 5×, rearrange | E12 | stationary | 30,071,439 | 17,577 | $1.7 \times 10^{-4}$ | 589 | 4 | $5.3 \times 10^{-1}$ | $2.2 \times 10^{-4}$ | repeats a counted run |
| NA12878 5×, rearrange | E12 | tie-free[b] | 45,221,239 | 26,385 | $1.1 \times 10^{-4}$ | 240,147 | 1,424 | $2.1 \times 10^{-3}$ | $1.5 \times 10^{-4}$ | repeats a counted run |
| NA12878 5×, second rearrangement | E12 | stationary | 30,137,918 | 17,610 | $1.7 \times 10^{-4}$ | 255 | 0 | – | – | distinct, not counted |
| NA12878 5×, second rearrangement[a] | E12 | tie-free[b] | 45,181,422 | 17,610 | – | 238,037 | 1,177 | $2.5 \times 10^{-3}$ | – | distinct, not counted |
| NA12878, grc-v2, second run | E2 | local (/7) | 291,494,266 | 28,957 | $1.0 \times 10^{-4}$ | 82,566,199 | 82,522 | $3.6 \times 10^{-5}$ | $1.1 \times 10^{-4}$ | repeats a counted run |
| NA12878, grc-v2, third run | E2 | local (/7) | 291,494,266 | 28,957 | $1.0 \times 10^{-4}$ | 82,566,199 | 82,522 | $3.6 \times 10^{-5}$ | $1.1 \times 10^{-4}$ | repeats a counted run |
| NA12878, rearrange, second run | E2 | stationary | 176,888,960 | 17,577 | $1.7 \times 10^{-4}$ | 3,178 | 4 | $5.3 \times 10^{-1}$ | $2.2 \times 10^{-4}$ | repeats a counted run |
| NA12878, rearrange, second run | E2 | tie-free[b] | 265,992,406 | 26,385 | $1.1 \times 10^{-4}$ | 1,413,951 | 1,424 | $2.1 \times 10^{-3}$ | $1.5 \times 10^{-4}$ | repeats a counted run |
| NA12878, rearrange, third run | E2 | stationary | 176,888,960 | 17,577 | $1.7 \times 10^{-4}$ | 3,178 | 4 | $5.3 \times 10^{-1}$ | $2.2 \times 10^{-4}$ | repeats a counted run |
| NA12878, rearrange, third run | E2 | tie-free[b] | 265,992,406 | 26,385 | $1.1 \times 10^{-4}$ | 1,413,951 | 1,424 | $2.1 \times 10^{-3}$ | $1.5 \times 10^{-4}$ | repeats a counted run |
| NA12878 2×, grc-v2, 6 threads | E4 | local (/7) | 19,529,017 | 28,957 | $1.0 \times 10^{-4}$ | 5,530,576 | 82,522 | $3.6 \times 10^{-5}$ | $1.1 \times 10^{-4}$ | repeats a counted run |
| NA12878 2×, grc-v2, 12 threads | E4 | local (/7) | 19,529,017 | 28,957 | $1.0 \times 10^{-4}$ | 5,530,576 | 82,522 | $3.6 \times 10^{-5}$ | $1.1 \times 10^{-4}$ | repeats a counted run |
| NA12878 2×, grc-v2, 19 threads | E4 | local (/7) | 19,529,017 | 28,957 | $1.0 \times 10^{-4}$ | 5,530,576 | 82,522 | $3.6 \times 10^{-5}$ | $1.1 \times 10^{-4}$ | repeats a counted run |
| NA12878 2×, grc-v2, 25 threads | E4 | local (/7) | 19,529,017 | 28,957 | $1.0 \times 10^{-4}$ | 5,530,576 | 82,522 | $3.6 \times 10^{-5}$ | $1.1 \times 10^{-4}$ | repeats a counted run |
| NA12878 2×, grc-v2, 32 threads | E4 | local (/7) | 19,529,017 | 28,957 | $1.0 \times 10^{-4}$ | 5,530,576 | 82,522 | $3.6 \times 10^{-5}$ | $1.1 \times 10^{-4}$ | repeats a counted run |

*continued on the next page*

| Run | Experiment | Rule | Class 1 reused | Class 1 audited | Class 1 bound | Class 2 reused | Class 2 audited | Class 2 bound | All reused, bound | In E8 |
| --- | --- | --- | ---: | ---: | --- | ---: | ---: | --- | --- | --- |
| NA12878 5×, grc-v2 | E5 | local (/7) | 49,559,406 | 28,957 | $1.0 \times 10^{-4}$ | 14,034,422 | 82,522 | $3.6 \times 10^{-5}$ | $1.1 \times 10^{-4}$ | repeats a counted run |
| NA12878 15×, grc-v2 | E5 | local (/7) | 145,750,045 | 28,957 | $1.0 \times 10^{-4}$ | 41,283,788 | 82,522 | $3.6 \times 10^{-5}$ | $1.1 \times 10^{-4}$ | repeats a counted run |
| NA12878 1%, grc-v2 | pilot | local (/7) | 2,916,138 | 28,957 | $1.0 \times 10^{-4}$ | 825,946 | 82,522 | $3.6 \times 10^{-5}$ | $1.1 \times 10^{-4}$ | repeats a counted run |
| NA12878 1%, grc-v2 | pilot | block (/3) | 2,916,138 | 28,957 | $1.0 \times 10^{-4}$ | 0 | 0 | – | $1.3 \times 10^{-4}$ | repeats a counted run |
| NA12878 1%, grc-v2 | pilot | vanish (/4) | 2,916,138 | 28,957 | $1.0 \times 10^{-4}$ | 794,217 | 79,385 | $3.8 \times 10^{-5}$ | $1.1 \times 10^{-4}$ | repeats a counted run |
| NA12878 1%, grc-v2 | pilot | /8 | 2,916,138 | 28,957 | $1.0 \times 10^{-4}$ | 869,934 | 86,969 | $3.4 \times 10^{-5}$ | $1.1 \times 10^{-4}$ | repeats a counted run |
| NA12878 1%, grc-v2 | pilot | local, no reach check | 2,916,138 | 28,957 | $1.0 \times 10^{-4}$ | 825,946 | 82,522 | $3.6 \times 10^{-5}$ | $1.1 \times 10^{-4}$ | repeats a counted run |
| NA12878 1%, rearrange | pilot | stationary | 1,769,906 | 17,577 | $1.7 \times 10^{-4}$ | 32 | 4 | $5.3 \times 10^{-1}$ | $2.2 \times 10^{-4}$ | repeats a counted run |
| NA12878 1%, rearrange | pilot | tie-free[b] | 2,661,330 | 26,385 | $1.1 \times 10^{-4}$ | 14,264 | 1,424 | $2.1 \times 10^{-3}$ | $1.5 \times 10^{-4}$ | repeats a counted run |

**Supplementary Table 11 | Genomes of the chromosome 21 pilot.** The 12 genomes written as deltas against GRCh38 chr21 (46,709,983 bases): four parent–child trios selected from the 1000 Genomes 30× phased panel (20220422 release) [23], with trio and role from IGSR’s pedigree file as each genome’s metadata records them. Edits per haplotype and by class after normalization, as the genome manifests on chain record them; a complex edit is any edit other than one substitution, a pure insertion or a pure deletion. Symbolic structural-variant alleles (71–104 per genome) and alleles that overlap an earlier one on the same haplotype (7–65 per genome) were left out and are counted in each genome’s metadata.

| Genome | Trio | Role | Haplotype 1 | Haplotype 2 | Substitutions | Insertions | Deletions | Complex | All edits |
|---|---:|---|---:|---:|---:|---:|---:|---:|---:|
| NA12878 | 1 | child | 42,371 | 39,501 | 67,336 | 6,938 | 6,966 | 632 | 81,872 |
| NA12891 | 1 | father | 42,414 | 42,818 | 69,956 | 7,241 | 7,372 | 663 | 85,232 |
| NA12892 | 1 | mother | 40,681 | 41,585 | 67,494 | 7,026 | 7,098 | 648 | 82,266 |
| NA19240 | 2 | child | 50,849 | 51,856 | 84,570 | 8,467 | 8,779 | 889 | 102,705 |
| NA19239 | 2 | father | 50,803 | 50,625 | 83,204 | 8,542 | 8,828 | 854 | 101,428 |
| NA19238 | 2 | mother | 52,078 | 52,599 | 86,194 | 8,697 | 8,873 | 913 | 104,677 |
| HG00514 | 3 | child | 40,648 | 41,561 | 67,502 | 6,960 | 7,081 | 666 | 82,209 |
| HG00512 | 3 | father | 40,391 | 42,478 | 68,015 | 7,009 | 7,195 | 650 | 82,869 |
| HG00513 | 3 | mother | 42,084 | 41,610 | 68,586 | 7,117 | 7,311 | 680 | 83,694 |
| HG00733 | 4 | child | 41,874 | 43,242 | 69,894 | 7,232 | 7,331 | 659 | 85,116 |
| HG00731 | 4 | father | 43,325 | 40,375 | 68,684 | 7,159 | 7,210 | 647 | 83,700 |
| HG00732 | 4 | mother | 43,486 | 42,580 | 70,611 | 7,229 | 7,543 | 683 | 86,066 |
| All | | | 531,004 | 530,830 | 872,046 | 89,617 | 91,587 | 8,584 | 1,061,834 |
